# Comparative genomics of centromere organization and variation in horse and donkey

**DOI:** 10.64898/2026.12.03.771245

**Authors:** Anna M. McKane, Andrew Orkney, Gahin Kim, Glennis A. Logsdon, Amanda M. de Mestre, Arunika Das

## Abstract

Centromeres, essential for chromosome segregation, typically contain rapidly evolving repetitive DNA that complicates comparative genomic analyses. Telomere-to-telomere (T2T) assemblies have revealed extensive centromere variation among humans, but comparisons between individuals remain limited in other mammals. Here, we analyzed 129 centromeres from 4 near-T2T horse and donkey genome assemblies to characterize interindividual variation and patterns of centromere organization across chromosomes and species. We found that corresponding satellite-based centromeric regions were more alignable between donkey assemblies than between horse assemblies (82.6% versus 58.1%), and the maximum fold difference in satellite array length was smaller in donkey (1.3-fold versus 2.4-fold). Interindividual alignability was lower at acrocentric than at metacentric and submetacentric centromeres in horse (51.3% vs. 73.1%), but not in donkeys (84.2% vs 85.7%). CpG methylation profiles reveled putative centromere dip regions (CDRs) that were 1.5-fold larger in the Thoroughbred horse (TB-T2T) than in the Burro donkey (EquAss-T2T). In TB-T2T, local sequence identity was 0.55% higher within putative CDRs than in nearby regions of the same satellite family. The corresponding difference in EquAss-T2T was near zero. To compare repeat organization across species with different satellite families, we developed “structural perplexity”, a measure of repeat complexity derived from sequence self-similarity matrices. In both species, structural perplexity was approximately 1.6-fold higher in acrocentric centromeres than in metacentric and submetacentric centromeres. Taken together, our analyses identify species differences in interindividual centromere variation and putative CDRs alongside a shared association between chromosome morphology and repeat complexity that can now be tested in other clades.

## INTRODUCTION

Centromeres are specialized chromatin structures defined epigenetically by the histone H3 variant centromere protein A (CENP-A) and serve as sites of kinetochore assembly, ensuring accurate chromosome segregation during cell division (Verdaasdonk and Bloom 2011; Tanaka et al. 2013). Despite this conserved function, the underlying centromeric DNA evolves rapidly, exhibiting extensive variation in sequence composition, organization, and genomic position both across species and among individuals, a phenomenon termed the centromere paradox (Sullivan et al. 2017; Arora et al. 2023; Henikoff et al. 2001). Recent advances in long-read sequencing and telomere-to-telomere (T2T) genome assembly algorithms have enabled comparisons of these previously inaccessible regions, revealing variation in satellite array length and organization (Logsdon et al. 2024; Dong et al. 2026; Hebbar et al. 2026; Francis et al. 2025; Gao et al. 2026). Importantly, such variation may have functional consequences, with variants in both genetic and epigenetic features associated with chromosome-specific susceptibilities to aneuploidy in humans (Mastrorosa et al. 2024b; Gao et al. 2026). In other species, centromere sequence and organization have rarely been compared across individuals, leaving the extent of interindividual variation poorly understood.

In horses and humans, aneuploidy accounts for a substantial fraction of early pregnancy losses, with some chromosomes disproportionately affected (Lawson et al. 2024; McKane et al. 2026; Shilton et al. 2020). Horses therefore offer an opportunity to characterize interindividual centromere variation in a large-animal model of aneuploidy. In particular, the frequent involvement of certain acrocentric chromosomes in both species motivates comparisons of centromere organization across chromosomes with different morphologies (McKane et al. 2026; Essers et al. 2023). Recent near-T2T assemblies provide the sequence resolution needed to compare these regions among chromosomes and between individual horses (Li et al. 2026; Liu et al. 2025).

The equid lineage also provides an evolutionary framework for these comparisons. The seven extant *Equus* species vary in chromosome number (2n = 32-66) and in their proportions of acrocentric, submetacentric, and metacentric chromosomes, reflecting a history of centric fusions, fissions, and centromere repositioning (Trifonov et al. 2012, 2008; Cappelletti et al. 2022). Several equid species also possess functional satellite-free centromeres, including one horse chromosome and 16 donkey chromosomes (Wade et al. 2009; Cappelletti et al. 2025; Piras et al. 2010; Cappelletti et al. 2022; Nergadze et al. 2018; Carbone et al. 2006). Previous studies have characterized the evolution of equid centromeric satellite families, including CENPB-sat and 37Cen, while recent T2T genome assemblies of the horse and donkey have revealed chromosome-specific differences in satellite organization and centromere position (Li et al. 2026; Cappelletti et al. 2025). How much these features vary between individuals, and which patterns of repeat organization recur across chromosome morphologies and species, remain open questions.

Here, we analyzed four near-T2T genome assemblies, two from horses and two from donkeys, to investigate centromere variation within and between species. We first compared satellite array length, sequence alignability, and sequence identity between individuals within each species and examined how these features varied among acrocentric and (sub)metacentric chromosomes. Leveraging methylation data produced for one assembly per species, we also characterized DNA methylation at satellite-based and satellite-free centromeres. A remaining challenge in the field is that rapid satellite sequence evolution complicates direct comparisons of centromeric repeat organization across species. We therefore developed a quantitative approach using eigendecomposition of sequence self-similarity matrices, called “structural perplexity”, to measure centromere organizational complexity and compare patterns across equid species and chromosomal morphologies that we anticipate can be applied to other clades. Together, these analyses characterize interindividual centromere variation in horse and donkey and provide a framework for testing whether the association between chromosome morphology and repeat complexity extends to species with different satellite families. By documenting centromere variation between individuals, this study aprovides a genomic foundation for future studies investigating the functional and reproductive consequences of such variation.

## RESULTS

### Comparative analysis of centromere organization in horse and donkey T2T assemblies

To characterize genetic variation in satellite-based centromere organization among chromosomes and between individuals, we analyzed two T2T assemblies each for horse (Thoroughbred and Mongolian) and donkey (Burro and Dezhou) (Supplemental Table S1; Li et al. 2026; Yang et al. 2025; Liu et al. 2025). We developed a standardized computational pipeline to characterize centromere repeat composition, sequence identity, and organization within centromeric regions and their flanks (Supplemental Fig. S1). Briefly, we generated species-specific repeat libraries by combining repeats identified *de novo* by RepeatModeler with previously characterized equid centromeric satellite families (37Cen, SAT2pl, CENPB-sat, EC137, and SatA-D, as applicable to each species; Piras et al. 2010a; Cappelletti et al. 2025; Nergadze et al. 2014a). We used these libraries to annotate the four assemblies and delineate candidate centromeric satellite arrays based on local repeat enrichment (Supplemental Tables S1-S5; Methods). Centromeric regions were subsequently visualized using ModDotPlot sequence self-identity heatmaps (Sweeten et al. 2024), allowing simultaneous assessment of repeat content, organization, and sequence homogeneity within and among centromeres in integrated “Butterfly Plots” (Supplemental Fig. S1, Methods). Pairwise alignments were additionally used to quantify sequence similarity and alignability between corresponding centromeric regions (Methods).

### Chromosome-specific satellite organization is broadly conserved between individual horses

The centromeric organization of a single horse genome was recently characterized in the Thoroughbred (TB) assembly, revealing chromosome-specific arrangements of satellite repeats and distinct patterns associated with chromosome morphology (Li et al. 2026). The availability of complete centromeric sequences from the TB and Mongolian horse genome assemblies now allow us to perform comparative analysis of all 31 autosomes and X and Y centromere sequences across individuals (Fig. 1). The assemblies represent horses from distinct backgrounds: a Mongolian horse sampled in China and a U.S-born mule whose TB haplotype comes from her dam, which is a breed with a long history of selection for racing (Li et al. 2026; McGivney et al. 2020; Liu et al. 2025).

**Figure 1:**
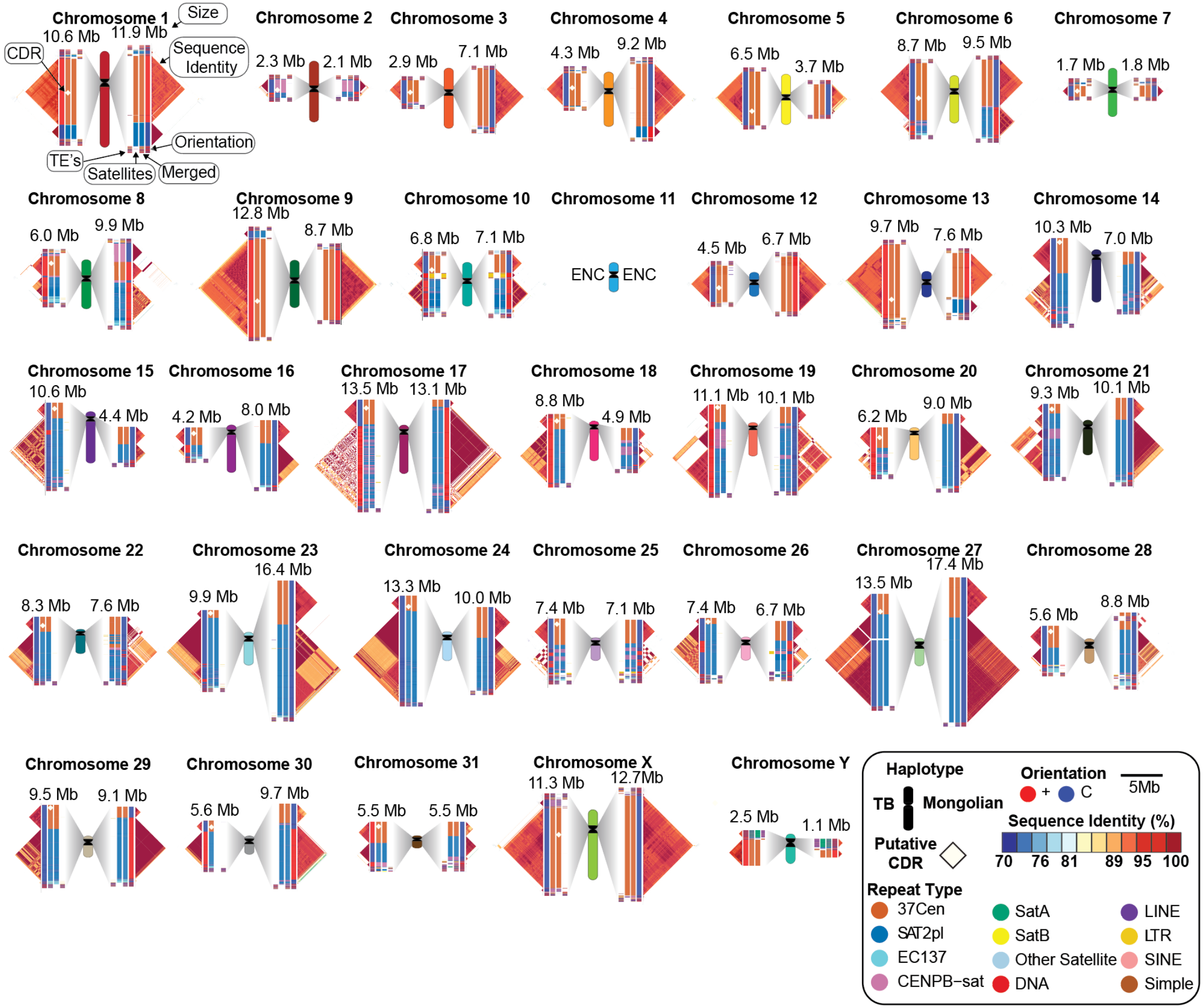
Overview of Centromere Genetic Diversity in Horses. Comparison of centromeres from the Thoroughbred (TB-T2T) and Mongolian (T2T-horse1.0) horses reveals both small- and large-scale variation in centromere sequence and structure. The TB centromeres are shown on the left and Mongolian on the right, flanking the chromosome cartoon. The lengths of the satellite arrays are indicated (Mb), and the colored bar tracks show TE content, satellite organization, total repeat content, and sequence orientation from closest to the chromosome outwards. Self-identity heatmaps generated by ModDotPlot are also shown. White diamonds in the “Merged” track of the TB-T2T (left) indicate positions of putative CDRs based on ONT methylation data. ENC, evolutionarily new centromere (satellite-free ECA11).

Centromere satellite organization was broadly similar between the TB and Mongolian horse assemblies, with chromosome-specific differences in satellite composition and arrangement (Fig. 1). Most centromeres (30/33) contained 37Cen arrays flanked by SAT2pl, with CENPB-sat interspersed within or adjacent to the SAT2pl arrays. Exceptions included satellite-free ECA11, ECA2, in which CENPB-sat replaced 37Cen as the predominant satellite, and ECA5, which lacked SAT2pl arrays. One striking feature was that 37Cen arrays were the dominant satellite type on metacentric and submetacentric chromosomes (ECA1-13 and X; first two rows and last row, Fig. 1), whereas on acrocentric chromosomes, SAT2pl typically comprised more than half of the satellite array (ECA14-31 and Y; last three rows, Fig. 1). The acrocentric Y chromosome was an exception, with a SAT2pl-to-37Cen ratio more similar to that of (sub)metacentric chromosomes.

ModDotPlot self-identity heatmaps revealed nested patterns of sequence similarity characterized by smaller regions of elevated sequence identity embedded within larger, satellite-specific blocks of self-similarity. As human CDRs have been reported to occur within locally homogeneous alpha-satellite arrays (Gao et al. 2026), and previous visual analyses of horse and donkey centromeres suggested that CENP-A localizes to regions of high sequence similarity (Li et al. 2026), we tested whether the more homogeneous regions coincided with candidate centromeric domains. To this end, we used ONT CpG methylation profiles of TB-T2T to identify local hypomethylated intervals, termed putative centromere dip regions (CDRs, white diamonds in Fig. 1; Methods). As methylation data were unavailable for the Mongolian assembly, this analysis was only performed for TB-T2T. We found that local sequence identity was indeed higher within putative CDRs than in the remaining active array, which we consider to be regions of the same satellite family outside the putative CDRs (mean paired difference, 0.55%; 95% CI 0.32-0.78; *n* = 31 chromosomes, two-sided paired t-test, Holm-adjusted *P* <0.001; Supplemental Fig. 2A). Gao et al. (2026) reported a difference in the same direction in humans, with mean sequence identity 0.19% higher within CDRs than in the rest of the active array (99.55% versus 99.36%). In TB-T2T, the five exceptions were chromosomes 14, 15, 23, 26, and 27, which exhibited higher median sequence identity in the remainder of the active array (Supplemental Table S6). Sequence identities in the CDR and active array were also higher than in inactive arrays comprised of other satellite families (both Holm-adjusted *P* < 0.05; Supplemental Fig. 2A). These patterns are consistent with models in which kinetochore-associated recombination promotes repeat homogenization within active centromeric domains and older evolutionary layers pile up at the periphery (Shepelev et al. 2009; Alexandrov et al. 1993).

### Satellite array length and composition vary between individual horses

We next compared the satellite array lengths and compositions across homologous centromeric regions to identify the extent of interindividual variation in centromere size and satellite abundance in the horse. Satellite array lengths varied considerably among chromosomes in TB and Mongolian and horse assemblies, ranging from 1.1 to 22.7Mb. Mean array lengths were slightly greater in the Mongolian than TB (8.9 vs 8.2 Mb), but this difference was not statistically significant (paired t-test, *P* = 0.173). Of the 32 satellite-based centromeres, 19 contained larger satellite arrays in the Mongolian, including 8 with greater than 1.5-fold expansion and a maximum of approximately 2.4-fold (Fig. 2A, Supplemental Table S7).

**Figure 2:**
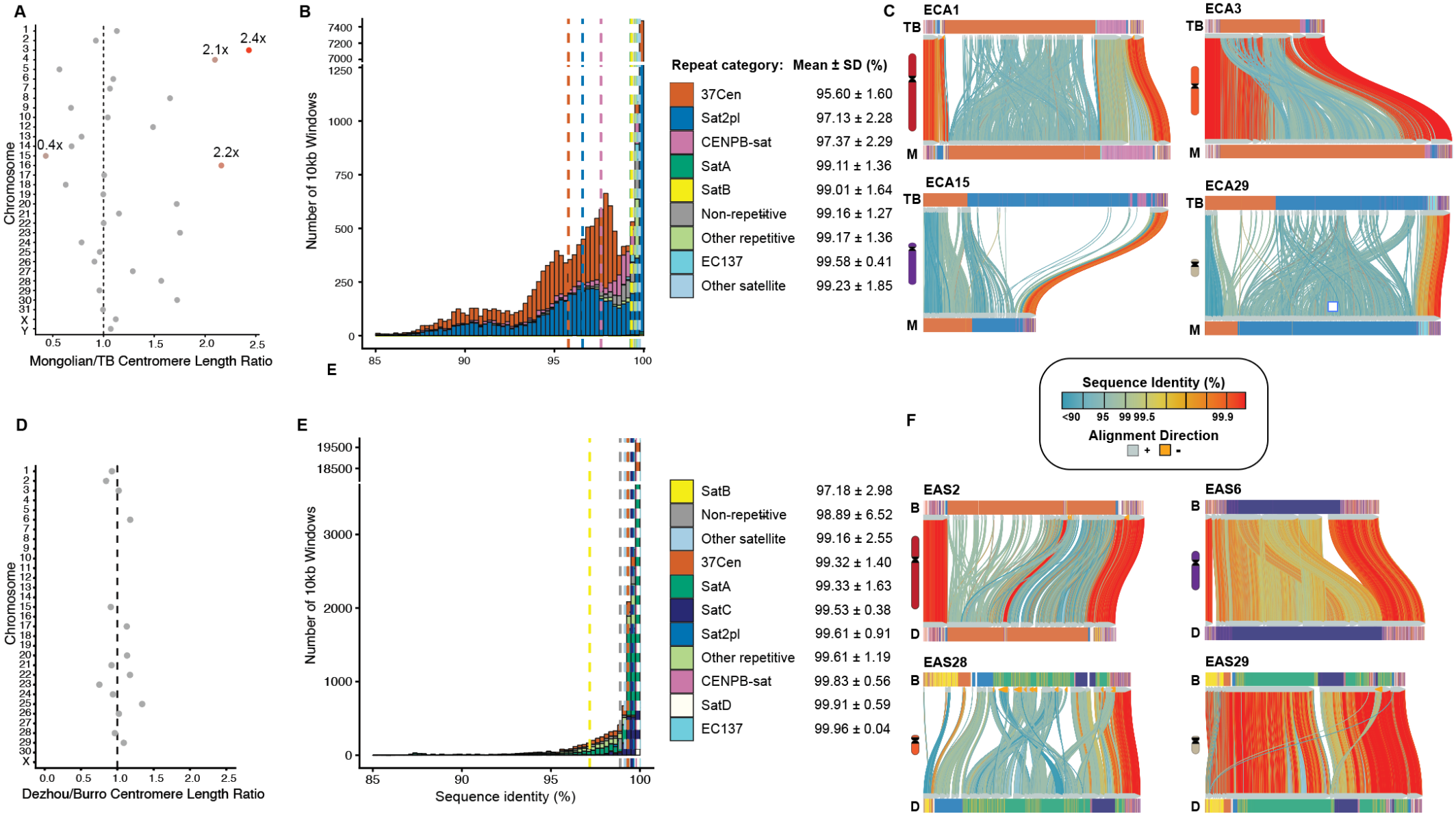
Chromosome-specific centromere sequence and structural variation between individuals. (A) Ratios of centromere satellite array lengths between Mongolian and Thoroughbred (TB) horse genomes for individual chromosomes. (B) Distribution of nucleotide sequence identity across corresponding centromeric regions between the TB and Mongolian genomes. Colored dashed lines indicate means of identities in different repeat categories which are listed to the right of the graph. (C) Representative whole-centromere alignments illustrating the greater sequence alignability generally observed between meta/submetacentric horse centromeres (e.g., ECA1 and ECA3) compared with acrocentric centromeres (e.g., ECA15 and ECA29). (D-F) Similar plots for Burro and Dezhou donkey. In (F), EAS2, whose centromeric architecture is shared between horse (ECA1), shows sequence alignability and identity comparable to that observed for horse metacentric centromeres. EAS6, characterized by a SatC-dominated centromeric array, shows higher sequence identity and alignability, with a prominent duplication accounting for much of the difference in centromere length between individuals. EAS28 and EAS29, syntenic to ECA3 and ECA29, are shown as representative acrocentric chromosomes.

Although the overall organization of satellite arrays was broadly similar between the two horse assemblies, we found that the abundance of individual satellite families varied considerably (Supplemental Fig. S3, Supplemental Table S7). To interpret these differences in the context of centromere function, we considered published CENP-A profiles, which agreed with our CDR analysis such that CENP-A is predominantly associated with 37Cen, with ECA2 and ECA11 as exceptions where CENP-A associated with CENPB-sat and non-satellite DNA, respectively (Cerutti et al. 2016; Li et al. 2026). We calculated fold changes only for centromeres containing the corresponding satellite family in both assemblies. CENPB-sat showed greater than twofold differences most frequently (15/32 centromeres), although its abundance differed by only 13% on ECA2 where it hosts CENP-A. Greater than twofold differences were also observed for SAT2pl (10/32), 37Cen (9/32), and EC137 (1/12; Supplemental Fig. S3). The largest relative decreases in the Mongolian assembly occurred for SAT2pl on ECA9 and CENPB-sat on ECA20, which were each present at approximately 5% of their abundance in the TB. The largest increase was for CENPB-sat on ECA18 (24.6-fold). SatA and SatB were present at three acrocentric centromeres each, with the greatest difference on ECA28, where SatB abundance in the Mongolian assembly was 12% of that in TB. Among autosomes, greater than twofold differences in 37Cen abundance were more frequent at acrocentric centromeres (6/18) than at metacentric or submetacentric centromeres (1/11, ECA3) (Supplemental Fig. S3), representing an emerging trend of centromere repeat differences associated with chromosome morphology.

### Acrocentric centromeres exhibit greater sequence and structural divergence between individual horses

To further characterize interindividual centromere variation beyond satellite array length and composition, we aligned corresponding centromeric regions and examined three features: (1) sequence alignability, (2) nucleotide identity within the alignable regions, and (3) structural variation in the satellite repeat organization. We reciprocally aligned centromeric regions between the two assemblies, extending each region into 500 kb of flanking sequence on each side expected to be more conserved and facilitate alignment of homologous regions, as previously observed in humans (Logsdon et al. 2024). Reciprocal alignments produced similar patterns (Supplemental Table S8); therefore, we present results using the TB as the reference unless otherwise indicated.

Overall, 58.1% of the TB centromeric and pericentromeric reference sequence aligned to the Mongolian assembly, with a wide range from 20.8% on ECA15 to 99.9% on ECA25 (Supplemental Table S8). Differences in alignability may reflect both nucleotide divergence and variation in repeat organization, although the repetitive nature of centromeric DNA complicates sequence alignment and interpretation. Notably, metacentric and submetacentric autosomes exhibited greater mean sequence alignability than acrocentric autosomes (73.1±23.9% versus 51.3±20.7%, respectively; Welch’s t-test *P* = 0.017). We observed the same pattern in the reciprocal comparison, with 65.1 ± 21.8% of Mongolian metacentric and submetacentric sequence aligning to the TB assembly, compared with 47.0 ± 20.4% of acrocentric sequence (Welch’s t-test, *P* = 0.031). These findings indicate greater sequence correspondence between these two individuals at metacentric and submetacentric centromeres compared to acrocentrics.

To determine which sequence components contributed to differences in alignability, we next examined alignment coverage across the major centromeric satellite families and surrounding non-satellite sequence. Regions not annotated as repetitive by RepeatMasker exhibited the greatest alignment coverage (94.75%), followed by other repetitive classes (e.g., transposable elements, simple repeats; 94.15%). In contrast, satellite sequences generally exhibited lower alignability. Among those, EC137 showed the highest alignability (88.5%), followed by CENPB-sat (57.3%), 37Cen (54.4%), and SAT2pl (43.9%) (Supplemental Table S8). Thus, differences in sequence alignability were particularly pronounced within the major centromeric satellite arrays, suggesting that these regions contribute substantially to the sequence and structural variation observed between individuals.

Since both nucleotide divergence and differences in repeat organization can affect alignability, we next examined nucleotide identity within the aligned portions of each repeat category. Non-annotated and other repetitive sequences each had a mean identity of approximately 99.2% between the assemblies (Supplemental Table S8). Among satellite families, 37Cen had the lowest mean identity (95.6± 1.6%), followed by SAT2pl (97.1± 2.3%), CENPB-sat (97.4 ± 2.3%), and EC137 (99.6 ± 0.4%) (Fig. 2B, Supplemental Figs. S4-S6). Interestingly, the lowest mean identity occurred in 37Cen, the satellite family most commonly associated with CENP-A (Cerutti et al. 2016). Within alignable centromeric sequence, mean nucleotide identity was 1.2% higher on metacentric and submetacentric chromosomes than on acrocentric chromosomes (97.3 ± 1.5% versus 96.1 ± 1.4%, respectively; Welch’s t-test *P* = 0.037). The histograms also showed differences in satellite composition between the two groups, with greater representation of 37Cen on metacentric and submetacentric chromosomes and of SAT2pl on acrocentric chromosomes (Supplemental Figs. S4-S6). Taken together, we found nucleotide identity and alignability patterns show marked differences associated with repeat categories and chromosome morphology.

Pairwise alignment visualizations using SVbyEye provided additional spatial context for these differences. Across chromosomes, the most contiguous alignments and regions of highest nucleotide identity were generally concentrated in the sequences flanking the major satellite arrays, whereas the satellite regions exhibited more fragmented patterns of sequence correspondence (Supplemental Figs. S7-S9). Several metacentric/submetacentric chromosomes, particularly ECA2, ECA3, ECA4, ECA7, and ECA10, retained extensive blocks of highly similar sequence, as did acrocentric ECA25. Notably, ECA13 exhibited inverted alignments within its 37Cen array, unlike the predominantly concordant orientations observed on other chromosomes (Supplemental Fig. S7).

The structural alignments also illustrated chromosome-specific differences in satellite abundance. On ECA3, the Mongolian assembly contained an approximately 4-Mb region of repeated sequence correspondence within the 37Cen array, consistent with a possible expansion (Supplemental Fig. S7). Similar patterns were observed within CENPB-sat on ECA8 and SAT2pl on ECA13, corresponding to 5.4-fold and 8.0-fold greater satellite abundance in Mongolian, respectively (Supplemental Fig. S3B, C). Repeated 37Cen alignment blocks were also observed within 37Cen on ECA23 and ECA26, which exhibited 5.7-fold and 3.3-fold differences in abundance, respectively (Supplemental Fig. S3A). These examples illustrate how differences in satellite abundance can be accompanied by changes in repeat organization, even when substantial nucleotide identity is retained.

In the TB-Mongolian assembly comparison, acrocentric centromeres showed lower sequence alignability and nucleotide identity, more frequent large differences in 37Cen abundance, and generally less contiguous sequence correspondence than metacentric and submetacentric centromeres.

### Donkey centromeres exhibit diverse but chromosome-specific satellite organization

Having identified substantial interindividual variation in horse centromeres, we next asked whether similar patterns were present in donkeys, which possess a greater diversity of centromeric satellite compositions and a higher proportion of satellite-free centromeres (Piras et al. 2010; Li et al. 2026). We compared the paternal donkey haplotype reconstructed from the sequenced mule (EquAss-T2T, referred to here as Burro) with an independently assembled genome from a male Dezhou donkey sampled in China (Yang et al. 2025; Li et al. 2026; Fig. 3). After identifying satellite-based centromeric arrays in both assemblies (Supplemental Table S4 and S5), we compared their satellite array length and composition, sequence alignability, nucleotide identity, and structural organization.

**Figure 3:**
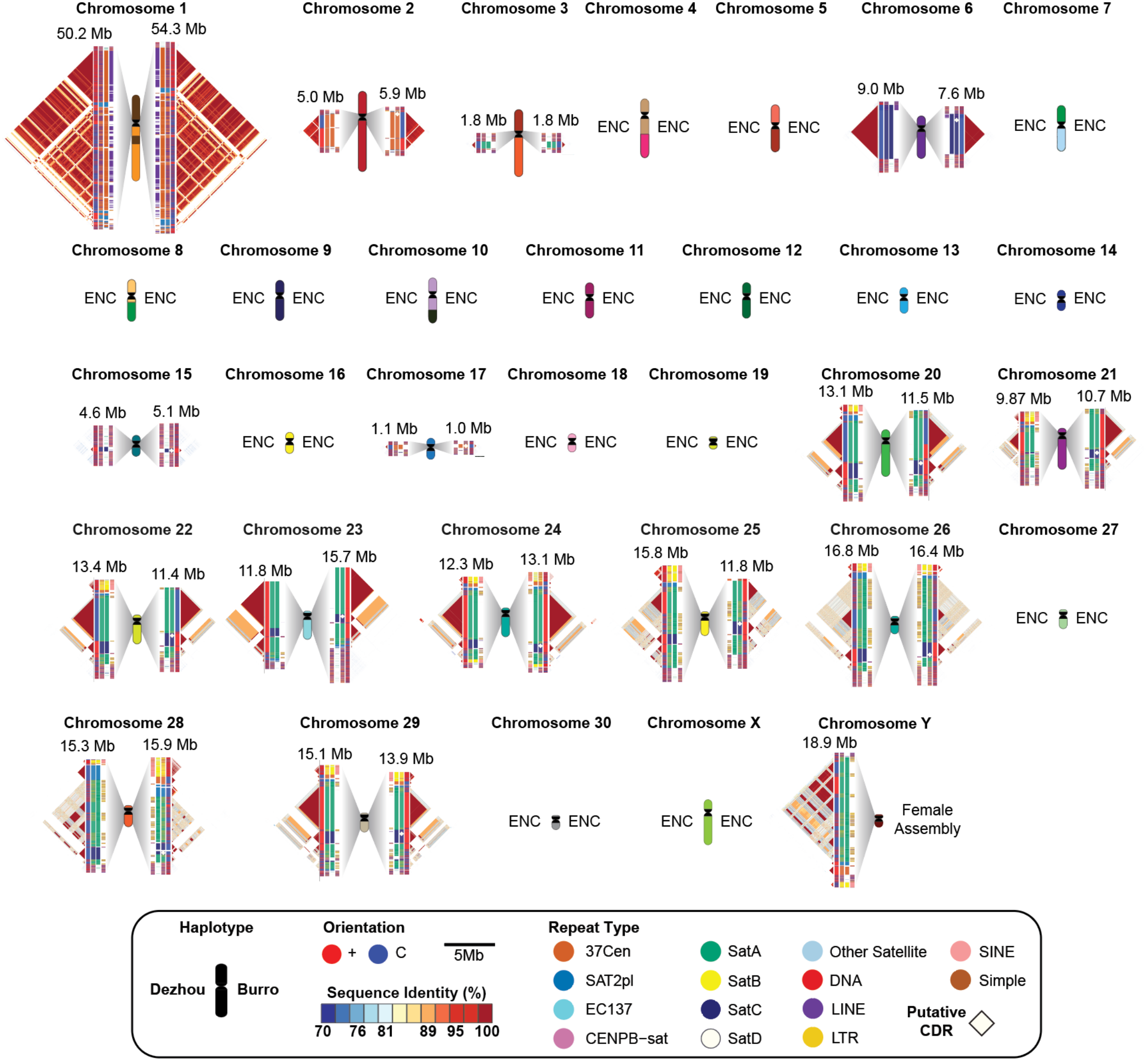
Overview of Centromere Diversity in Donkeys. Comparison of the Burro (EquAss-T2T) and Dezhou (CAU_T2T_donkey1.0) centromeres illustrates variation in centromere sequence and structure across chromosomes and between individuals. The chromosomes are colored by their synteny to the horse. The Burro centromeres are shown on the right and the Dezhou on the left. The lengths of the satellite arrays are indicated, and the colored bar tracks show TE content, satellite organization, total repeat content, and sequence orientation from closest to the chromosome outwards. Self-identity heatmaps generated by ModDotPlot are also shown. White diamonds in the merged repeat track of the EquAss-T2T (Burro; right) indicate positions of putative CDRs based on ONT methylation data. ENC, evolutionarily new centromere.

Donkey centromeres are characterized by a greater diversity of satellite families, and unlike horses, which possess only one satellite-free centromere, 16 donkey centromeres lack satellite arrays (EAS4, EAS5, EAS7-14, EAS16, EAS18, EAS19, EAS27, EAS30, and EASX) (Nergadze et al. 2018; Carbone et al. 2006). Among satellite-based centromeres, EAS1, EAS2, EAS3, and EAS17 contained predominantly 37Cen-based arrays but differ in their surrounding repeat composition (Fig. 3). EAS2 exhibited the 37Cen and SAT2pl organization similar to what we observed in horse metacentric centromeres, whereas EAS1 contained interspersed LINE/L1 elements and EAS3 contained a flanking SatA array. In contrast, EAS6 and EAS15 contained SatC-based centromeres, with CENP-A enrichment previously demonstrated within these arrays (Li et al. 2026; Cappelletti et al. 2025). Most remaining satellite-based acrocentric centromeres exhibited a broadly similar arrangement of SatC flanked by SatA, with variable contributions from 37Cen, SAT2pl, and SatB. These chromosome-specific arrangements were largely similar between the Burro and Dezhou, although Dezhou frequently contained additional flanking SAT2pl or SatB arrays.

In TB-T2T, putative CDRs generally occurred in more homogeneous regions of their satellite families (Supplemental Fig. S2A). However, in the EquAss-T2T, we detected no difference between these regions (mean paired difference, −0.0006 percentage points, 95% CI −0.048 to 0.047, n = 13 chromosomes, Holm-adjusted *P* = 0.98, Supplemental Table S9, Supplemental Fig. S2B). Among nine chromosomes with additional inactive satellite arrays, local sequence identity in those satellites was approximately 0.10% lower than both within CDRs and in the active array (Holm-adjusted *P* = 0.031 and *P* <0.001, respectively; Supplemental Fig. S2B). The mean sequence identities for these three groups were 99.84%, 99.84%, and 99.82% in EquAss-T2T, which was notably higher than values in the TB-T2T which were 99.06%, 98.51%, and 96.85%, respectively. This may reflect differences in the evolutionary timing or mechanisms of satellite repeat homogenization between the two species, though we note that analysis of additional individuals is needed to establish the consistency of these patterns.

### Satellite array lengths are broadly conserved despite differences in individual repeat abundance

Total centromeric satellite array lengths were more similar between the Burro and Dezhou donkey assemblies than between the horse assemblies, despite ranging from 1.0 Mb to 54.3 Mb across donkey chromosomes, with the largest observed on EAS1 in Burro. No significant difference in total array length was observed between individuals, and the maximum chromosome-specific difference was only 1.3-fold (Fig. 2D). In contrast, we found that individual satellite families exhibited substantial differences in abundance (Supplemental Fig. S10). For example, SatB abundance on EAS25 was 305-fold greater in Dezhou than Burro (1.68 Mb vs. 5.5 kb), whereas 37Cen abundance on EAS28 was approximately 10-fold greater in Burro. These large differences were restricted to acrocentric centromeres, with no satellite family differing by more than twofold among satellite-containing metacentric/submetacentric centromeres. Across centromeres containing the corresponding satellite in both assemblies, 37Cen and SAT2pl most frequently exhibited greater than twofold differences (4/12 and 5/12 centromeres, respectively; Supplemental Fig. S10; Supplemental Table S10). Thus, despite similar total array lengths, we discovered substantial interindividual chromosome-specific differences in satellite composition, particularly among acrocentric chromosomes.

Non-centromeric satellite arrays, predominantly located near donkey chromosomal termini, exhibited substantially greater variation between assemblies than centromeric arrays. Their differences in satellite abundance, sequence alignability, nucleotide identity, and structural organization are presented in Supplemental Figs. S11-S12 and Supplemental Tables S10 and S11.

### Donkey centromeres exhibit high sequence similarity with localized differences in repeat organization

Reciprocal alignments, using the same approach applied to the horses, produced broadly similar results (Supplemental Table S11, Methods); therefore, we report Burro-reference comparisons unless otherwise indicated. Across chromosomes, 82.6% of centromeric sequence was alignable between assemblies, ranging from 59.2% for EAS28 to 98.4% for EAS17. This exceeded the 58.1% observed between horse assemblies. Also, unlike horses, alignability did not differ significantly between metacentric/submetacentric and acrocentric donkey centromeres (85.7±12.3% versus 84.2±13.2%, respectively; Welch’s t-test *P* = 0.826).

Sequence alignability also varied among repeat categories. EC137, present on only two chromosomes and comprising just 9.5 kb, was completely alignable between individuals. SatD, CENPB-sat, SatA, SAT2pl, and SatC also exhibited high alignability (99.5%, 92.4%, 92.0%, 91.9%, and 88.6%, respectively), whereas 37Cen and SatB showed lower values (78.7% and 75.7%, respectively). Interestingly, non-annotated sequences exhibited lower mean alignability than most satellite families (80.1±24.3%), comparable to other, non-satellite, repetitive sequences (83.6±18.2%). This contrasted with the high sequence alignability and nucleotide identity observed in the flanking regions of centromeric arrays in SVbyEye plots (Supplemental Fig. S15), suggesting that the lower overall alignability of these categories may reflect their distribution within the more structurally variable portions of the analyzed regions.

In contrast to sequence alignability, nucleotide identity within the alignable regions was consistently high across repeat categories. Non-annotated sequences and other repetitive sequences exhibited mean identities of 99.3±1.0% and 99.3±1.2%, respectively (mean±SD), while all satellite families also exceeded 99% identity except SatB (95.6%). Mean nucleotide identity did not differ significantly between metacentric/submetacentric and acrocentric centromeres (99.6±0.2% each; Welch’s t-test *P* = 0.839), contrasting with the morphology-associated differences observed in horses.

SVbyEye visualizations further revealed extensive sequence correspondence between Burro and Dezhou centromeres, although alignment patterns varied among chromosomes (Supplemental Fig. S15). EAS2 and EAS17, which contain predominantly 37Cen-based arrays analogous to horse ECA1 and ECA12, respectively (Fig 3), exhibited more fragmented alignments within the satellite arrays than most donkey centromeres, resembling their horse counterparts. In contrast, the SatC-based centromeres of EAS6 and EAS15 retained high sequence identity across their arrays (approximately 95-99.5%), although a putative duplication was evident in Dezhou relative to Burro. Acrocentric centromeres generally exhibited extensive sequence correspondence, particularly EAS24, whereas EAS28 showed more fragmented alignments and lower nucleotide identity. Differences in the relative positioning and orientation of corresponding satellite-rich sequences were also observed in EAS24 and EAS25, where sequences located distally in Burro appeared near the beginning of the corresponding Dezhou arrays.

Taken together, the Burro and Dezhou assemblies exhibited broadly similar chromosome-specific centromere repeat organization, relatively high sequence alignability and nucleotide identity, and similar total satellite array lengths, despite substantial chromosome- and satellite-specific differences in repeat abundance and arrangement. Corresponding centromeres were more similar in sequence between the two donkey assemblies than between the two horse assemblies. In donkey, interindividual alignability and nucleotide identity were similar across chromosome morphologies, whereas both differed between acrocentric and metacentric or submetacentric centromeres in the horse. We later examine whether chromosome morphology is associated with repeat complexity within centromeres in each species.

### CpG methylation profiles distinguish putative centromere dip regions and satellite arrays in horse and donkey

In human centromeres, localized regions of CpG hypomethylation, called centromere dip regions (CDRs), co-localize with CENP-A enrichment within α-satellite arrays (Gershman et al. 2022). Thus, to further validate the centromeric identity of the identified arrays and examine methylation profiles of horse and donkey centromeres, we assessed CpG DNA methylation in the satellite arrays and known ENC regions in the TB-T2T and EquAss-T2T by analyzing methylated bases in ONT reads and identifying putative CDRs with CDR-Finder (Mastrorosa et al. 2024a; Methods; Fig. 4A and 4C). In the TB-T2T assembly, we identified putative CDRs on all 31 autosomes and on chromosome X (Supplemental Table S12; Supplemental Figs. S16-S21). Chromosome Y could not be evaluated as it was derived from a separate Arabian individual for which raw reads were not available. In the EquAss-T2T assembly, we identified putative CDRs on 28 out of 30 autosomes and on chromosome X (Supplemental Table S13; Supplemental Figs. S22-S27). Interestingly, even though the TB-T2T and EquAss-T2T haplotypes originate from the same mule, EquAss-T2T CDRs averaged 106kb and were 43.9 kb shorter on average than those in TB-T2T (95% CI, 24.2-63.7 kb shorter, *P* < 0.001, linear regression with chromosome-clustered standard errors, Fig. 4D). We could not confidently call CDRs in EAS1 or EAS3, which is likely attributable to errors in the assemblies. EAS1 has a very long and complex satellite array (50.2Mb) with 6.4% and 0.08% of sequence flagged for errors by NucFlag using HiFi and ONT data, respectively (Supplemental Table S14). At the CENPB-sat array on EAS3 associated with CENP-A enrichment in published profiles (Li et al. 2026), manual inspection revealed a shallow, approximately 20-kb methylation dip that was not detected by CDR-Finder. Methylation reached a minimum of 85.6%, compared with a mean of 91.4% across the adjacent 50-kb flanks on either side. While this may be a potential CDR, NucFlag flagged this region as a potential assembly misjoin, complicating interpretation of its methylation profile. Putative CDRs identified by CDR-Finder for EAS1 and by manual inspection for EAS3 are detailed in Supplemental Table S6, but as these may be artifact of assembly errors, we exclude them from further analyses. Four donkey chromosomes contained multiple candidate dips separated by more than 500kb (EAS13, EAS19, EAS27, and EAS29), similar to what has been observed in a subset of human centromeres (Gao et al. 2026). However, whether these dips correspond to distinct CENP-A domains or reflect methylation variation unrelated to centromere function remains unresolved.

**Figure 4:**
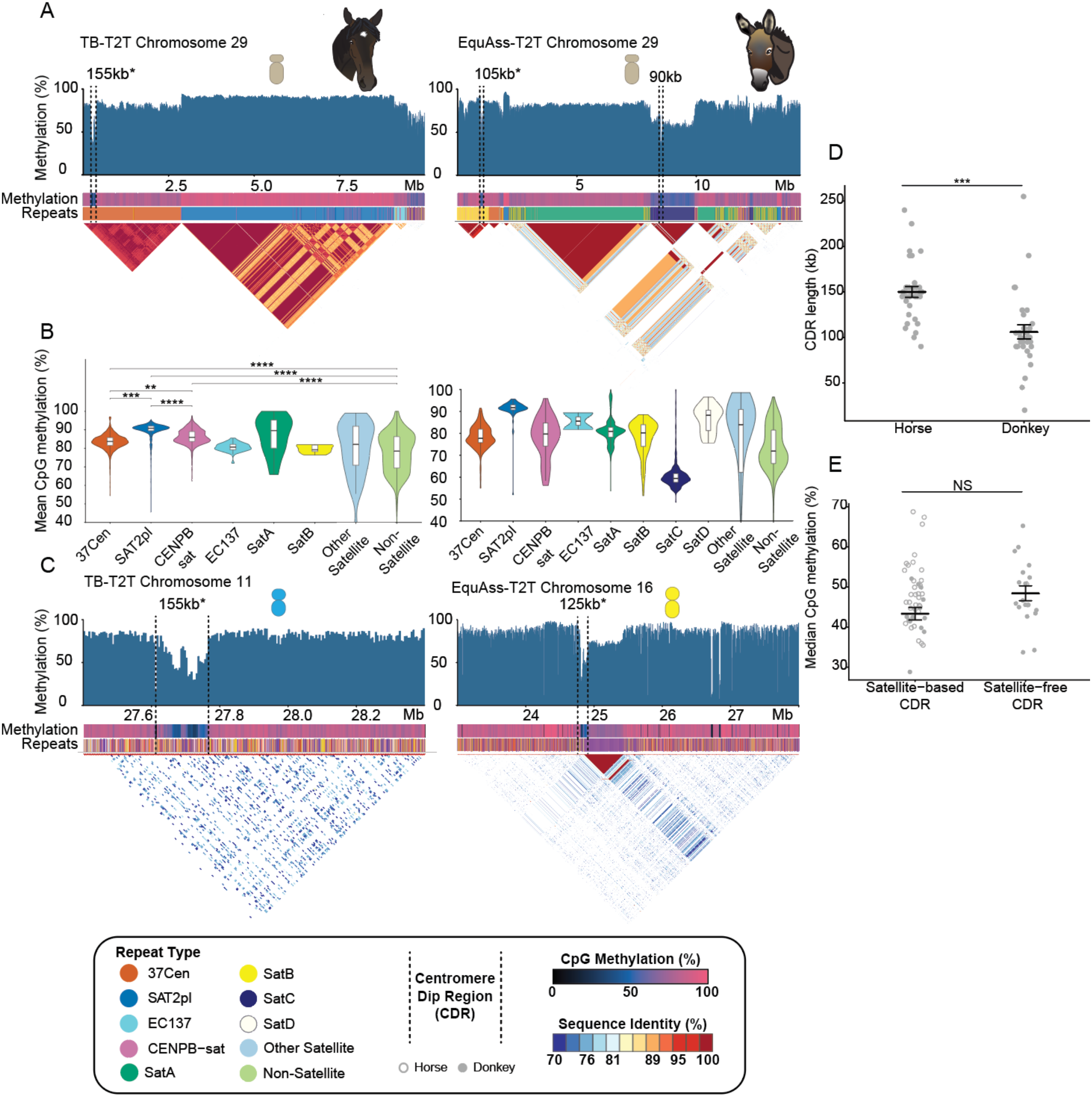
Variation in CpG methylation and local sequence identity at horse and donkey centromeres. (A) Representative CpG methylation profiles of satellite-based centromeres on chromosome 29 in TB-T2T (left) and its homolog in EquAss-T2T (right). Bars show ONT-derived CpG methylation in 5-kb bins. Below each profile, a methylation heatmap, a repeat annotation track colored by repeat type, and a ModDotPlot self-identity heatmap show the same region. Dashed lines delimit putative centromere dip regions (CDRs). Asterisks next to CDR lengths indicate CDRs contain multiple local methylation minima, whose coordinates are listed in Supplemental Table S13 and S14. (B) Distributions of mean CpG methylation per 50-kb window by repeat category at satellite-based centromeres in TB-T2T (*n* = 31 chromosomes; left) and EquAss-T2T (*n* = 14 chromosomes; right). Inset boxplots show the median and interquartile range of the window means. Pairwise comparisons used chromosome-paired Wilcoxan signed-rank tests with Holm adjustment. Asterisks indicate adjusted *P* values (\**P* < 0.05, \*\**P* < 0.01, \*\*\**P* < 0.001). (C) Representative CpG methylation profiles of satellite-free centromeres on chromosome 11 in TB-T2T and chromosome 16 in EquAss-T2T. (D) Lengths of putative CDRs in TB-T2T and EquAss-T2T. Points represent individual CDRs, and bars show means ± chromosome-clustered SEM. We compared putative CDR lengths using linear regression and standard errors clustered by chromosome within species. (E) CpG methylation within putative CDRs at satellite-based and satellite-free centromeres. Each point shows median of 50-kb window mean CpG methylation for individual CDRs. Horizontal bars show model-estimated means for each centromere type, averaged equally across horse and donkey. Error bars show ± standard error, with clustering by chromosome within species.

Outside putative CDRs, we calculated mean CpG methylation for each satellite family on each chromosome. The median across chromosomes was higher in SAT2pl (90.9%) than in 37Cen (82.8%) and CENPB-sat (86.3%, Paired chromosome-level Wilcoxon test with Holm-adjusted *P* < 0.01 for both; Fig. 4B). SAT2pl CpG methylation also trended higher than EC137 (80.3%, P = 0.053). Median methylation in 37Cen, SAT2pl, and CENPB-sat were also all significantly higher than non-satellite sequence, whose median methylation was 71.9% (all adjusted *P* < 0.01; Fig. 4B). In EquAss-T2T, similar trends were observed, though none of the comparisons reached statistical significance. Strikingly, SatC, a satellite only found in the donkey and Burchell’s zebra (Cappelletti et al. 2025), had a median methylation of just 59.5%. Yet, within these arrays, we identified narrower local dips that we called putative CDRs (median methylation of 41%). We report both the extended intervals of hypomethylation and the narrower putative CDR domains in Supplemental Table S13.

We identified putative CDRs at satellite-free centromeres in both TB-T2T and EquAss-T2T (Fig. 2C; Supplemental Figs. S17, S22-27). In separate linear regressions including species and centromere type as predictors, we detected no difference in putative CDR length between satellite-free and satellite-based centromeres (*P* = 0.28). There was a trend, although not statistically significant, to higher CpG methylation in CDRs at satellite-free centromeres (95% CI, -0.26 to 9.68%, *P* = 0.062, Fig. 4E).

### Chromosome morphology predicts structural perplexity of centromeres in *Equus*

Our analyses thus far evaluate local sequence identity, alignability, and structural variation within a species including the candidate centromeric domains. However, this does not capture broader patterns of repeat organization between horse and donkey centromeres with respect to both shared and diverged features and whether these patterns vary with chromosome morphology. Extensive evolution of satellite composition and identity between horse and donkey complicates direct comparison of centromere structure between species. We hence developed an approach based on eigendecomposition of sequence self-similarity matrices to quantify patterns of internal sequence organization independently of repeat identity (Methods). We illustrate our approach using the Thoroughbred ECA19 centromere (Fig. 5A). The leading eigenvectors highlight major blocks of self-similar sequence, and their associated eigenvalues quantify how much each component contributes to the overall self-similarity pattern.

**Figure 5:**
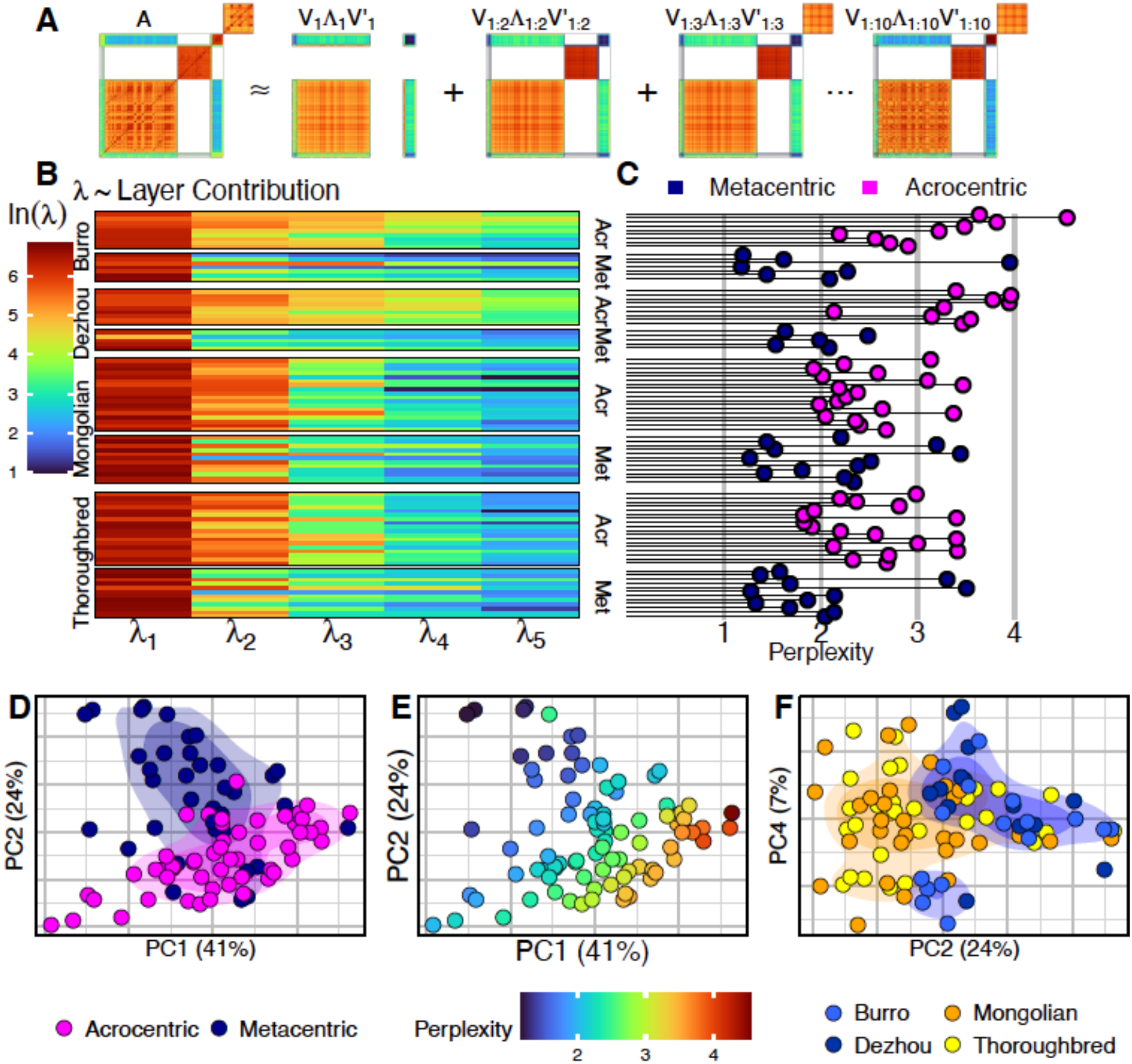
Structural quantification of nested layers of self-similarity reveals a profile of more perplex organization in acrocentric chromosomes, with structural variation distinguishing both chromosome morphology (metacentric/acrocentric) and species. (A) Eigen-decomposition segments the self-similarity matrix of centromere sequence identity ‘**A**’ along its major nested layers (Thoroughbred chromosome 19 centromere depicted). (B) Eigenvalues (λ) can be visualized as a spectrum distilling a representation of structural variety in nested layers of the centromere. Eigen-spectra for all satellite-based autosomal centromeres are grouped by chromosome morphology and lineage (Thoroughbred, Mongolian, Dezhou, Burro). (C) Structural perplexity of the nested layers of the centromere computed from truncated eigen-spectra-a measure of organizational complexity. (D) Chromosome morphology emerges as a salient structure in an analysis of latent structure. (E) Structural perplexity is highly correlated with emergent latent structural variety. (F) Intra-specific variety does not explain salient patterns of structural variety. Direct appraisal of the first 5 values of spectra computed for satellite-based centromeres (Fig 5B) reveals distinct patterns among species and chromosome morphology (metacentric/submetacentric and acrocentric). The first eigenvector accounted for more than half of the variance in 92% of Thoroughbred, 92% of Mongolian, 100% of Dezhou, and 86% of Burro metacentric/submetacentric centromeres, compared with 72%, 78%, 67%, and 67% of acrocentric centromeres, implying simpler structural organization of metacentric/submetacentric centromeres, and a more complex profile of structural features in acrocentric centromeres, especially in the donkey.

This approach provides two downstream quantitative analyses. Firstly, we define a metric called “structural perplexity” as a proxy of the heterogeneity of nested layers within the centromeres (Fig. 5B-C). Secondly, we perform a principal component analysis (PCA) allowing us to interrogate the clustering of centromeres by morphology and species (Fig. 5D-F). As our approach depends on the emergent properties of self-similarity matrices, rather than the direct correspondence of repeats across samples, it is agnostic to the exact identity of sequence repeats.

We observe higher perplexity in centromeres of acrocentric chromosomes, compared to metacentric/submetacentrics and this difference is larger in Donkey, an insight which was not accessible by direct analysis of estimated structural variants (Fig. 5C).

In our second approach, the first two principal components explained a combined 65% of variance and separated centromeres belonging to metacentric/submetacentric and acrocentric chromosomes in both horse and donkey (Fig. 5D). This division was highly correlated with structural perplexity (Fig. 5E). Beyond this primary distinction by chromosome morphology, PC2 and PC4 revealed a subtler separation between horse and donkey (Fig. 5F), suggesting that structural divergences in nested layers of centromere self-similar sequences systematically reflect macroevolutionary divergence. In contrast, inter-individual variation within species did not exhibit clear clustering in the latent space and resembled a profile of Gaussian noise (Fig. 5F). Our holistic analysis reveals patterns that were not captured by the unitary metrics such as sequence alignability. For example, we observe trends in clustering by chromosome morphology are reproduced in both horse and donkey highlighting that both have differences in meta/submetacentric compared to acrocentric centromeres, which was not apparent from a direct alignment in the donkey. This underscores the utility of further developing spectral methods.

In sum, our analyses of latent structural properties of *Equus* centromeres revealed consistent differences in the organization of nested sequence layers between metacentric/submetacentric and acrocentric centromeres across horse and donkey, despite turnover of centromeric satellite sequences. This pattern persists across Equid species and transcends direct synteny between chromosomes. These findings suggest that centromere sequence organization may reflect both shared evolutionary processes associated with chromosome morphology and lineage-specific histories of centromere evolution. We anticipate that this measure can now be applied to other clades with resolved centromere sequences.

## DISCUSSION

Here, we used T2T genome assemblies to compare centromere organization among individuals and across equids with distinct karyotypic histories. Corresponding centromeres generally retained similar arrangements of satellite families between individuals, even when array lengths differed substantially. These differences were more pronounced between the two horse assemblies, where array lengths differed by up to 2.4-fold, than between the two donkeys, where they differed by up to 1.3-fold. This variation in array length and organization parallels observations from human centromere haplotypes (Logsdon et al. 2024; Mastrorosa et al. 2024b; Gao et al. 2026), suggesting similar mechanisms contribute to their variability. For instance, unequal recombination and replication slippage could change repeat copy number while preserving the broader arrangement of satellite families (Ugarković and Plohl 2002). With just two assemblies per species, the greater variation observed in the horse pair could reflect the histories of the individuals sampled as well as differences in centromere evolution between the species. Additional genomes would help establish how much interindividual variation is typical of each species.

In the horse pair, the extent of interindividual variation also depended on chromosome morphology. Acrocentric centromeres generally contained a larger proportion of SAT2pl, yet they also showed greater variation in 37Cen abundance, the satellite family most commonly associated with CENP-A in the horse (Cerutti et al. 2016). Greater than twofold differences in 37Cen abundance occurred at 6 of 18 (33%) acrocentric centromeres and 1 of 11 (9%) metacentric or submetacentric centromeres. Mean interindividual alignability was also lower at acrocentric centromeres (51.3% versus 73.1%). The donkey pair showed little difference in alignability between morphology groups, but acrocentric centromeres had approximately 1.6-fold greater structural perplexity in both species. The donkey result illustrates what structural perplexity adds to pairwise alignments such that centromeres can differ in the internal arrangement of their repeats even when the extent of sequence conservation between individuals is similar. It also underscores the importance of developing metrices like spectral perplexity to enable analyses of complex sequences spanning species to capture shared features – we expect this will open future avenues of exploration for other clades with rapid evolutionary changes. The greater interindividual divergence at acrocentric horse centromeres is particularly interesting in the context of chromosome segregation and aneuploidy. Studies in humans have implicated variation in centromeric satellite array size and asymmetry between homologous centromeres in susceptibility to chromosome-specific aneuploidy, particularly trisomy 21 (Contreras-Galindo et al. 2017; Mastrorosa et al. 2024b). Chromosomal abnormalities are also a major contributor to early pregnancy loss in horses, with certain acrocentric chromosomes disproportionately affected by aneuploidy (Lawson et al. 2024; McKane et al. 2026; Shilton et al. 2020). Although the distribution of aneuploidies in pregnancy loss does not necessarily reflect chromosome-specific missegregation rates, these observations raise the possibility that natural centromere variation contributes to differences in segregation susceptibility. Characterizing naturally occurring centromere variation in equids therefore provides a foundation for future studies investigating the relationships between centromere sequence, kinetochore organization, and chromosome segregation in equids.

One explanation for the shared morphology association is that some acrocentric centromeres have retained ancestral positions long enough for successive rounds of satellite expansion and rearrangement to leave layers of self-similar sequence (Shepelev et al. 2009). Reconstructions suggest that the ancestral perissodactyl karyotype was predominately acrocentric and that subsequent fusions and centromere repositioning helped shape extant equid karyotypes (Trifonov et al. 2012, 2008; Cappelletti et al. 2025). Where present-day acrocentrics retain ancestral centromere positions, successive rounds of satellite expansion may have left distinct layers of self-similar sequence contributing to the higher structural perplexity observed here.

The additional satellite families in donkey acrocentric arrays offer another way to examine that history. They could reflect amplification in the donkey lineage and contraction and/or loss in the horse. The satellite DNA library model provides a framework for these possibilities because related species can retain the same families at different abundances (Fry and Salser 1977; Ugarković and Plohl 2002). For example, SatA and SatB have been detected across sampled equids, whereas SatC has been detected in donkey and Burchell’s zebra (Cappelletti et al. 2025). The high variability in these families between the pairs of centromeres examined here supports the idea that they are dynamic between individuals.

CpG methylation profiles allowed us to ask how candidate centromeric domains are situated within this repeat architecture. Putative centromere dip regions (CDRs) occurred at both satellite-based and satellite-free centromeres, consistent with prior observations of methylation dips at satellite-free centromeres in the eastern hoolock gibbon (Hartley et al. 2025). In EquAss-T2T, the broadly hypomethylated SatC arrays contained narrower dips, illustrating why methylation should be interpreted relative to the surrounding sequence when delineating candidate domains. In TB-T2T, mean local sequence identity was 0.55% higher inside putative CDRs than in the remaining active array (99.06% versus 98.51%). This enrichment parallels the pattern reported for human CDRs within active α-satellite arrays (Gao et al. 2026). In EquAss-T2T, mean local identity was approximately 99.84% both within and outside putative CDRs. Recent expansion of closely related repeats or homogenization extending beyond the dip could produce this high background identity and leave little contrast at the CDR boundary. The TB-T2T result is consistent with kinetochore-associated repeat homogenization (AIexandrov et al. 1993; Shepelev et al. 2009).

In summary, our comparative analyses of equid centromeres revealed substantial interindividual variation in satellite arrays alongside a shred association between chromosome morphology and repeat organization in horse and donkey. CpG methylation profiles identified putative CDRs at both satellite-based and satellite-free centromeres and showed that their relationship to local sequence homogeneity differed between the two assemblies examined. These findings provide a foundation for investigating how centromere sequence and epigenetic state evolve and whether naturally occurring variation in these features contributes to chromosome-specific susceptibility to segregation errors.

## METHODS

### Species-specific repeat libraries and genome annotation

We developed custom species-specific repeat libraries for the horse and donkey to annotate their respective genomes for satellite repeats, transposable elements, and other repetitive sequences. For each species, we generated a *de novo* repeat library from the corresponding reference genome using RepeatModeler v2.0.7, including the LTR discovery pipelines with the -LTRStruct option (Flynn et al. 2020). Due to known poor default repeat classification in this pipeline, we reclassified the resulting libraries using RepeatClassifier with a customized classification database comprising of merged mammalian and vertebrate RepBase libraries (version 30.12). The reclassified libraries were subsequently merged with these mammalian and vertebrate repeat libraries to generate a preliminary library.

Initial genome annotation using the preliminary libraries revealed several misannotations relative to previously published equid centromere repeat annotations (Li et al. 2026), including complete absence of CENPB-sat from annotated centromeres, misclassification of 37Cen and CENPB-sat as SAT2pl, and annotation of RepeatModeler-derived sequences as satellite repeats without assignment to known equid centromere repeat families (e.g., rnd-5_family-11546). We therefore performed additional manual curation of the repeat libraries. First, we assembled a reference library of known equid centromere repeats identified in previous studies using CENP-A ChIP-seq in equid species (Cerutti et al. 2016; Cappelletti et al. 2025; Nergadze et al. 2014). We generated a local BLAST database from each RepeatModeler library, and the known equid centromere repeat library was queried using BLASTn (-outfmt 6, -evalue 1e-10). RepeatModeler-derived sequences overlapping known equid centromere repeats were removed, and the curated RepeatModeler library was merged with the equid centromere repeat library after removal of duplicate sequences.

This curation eliminated misannotation of equid centromere repeats as rnd-designated sequences but did not resolve misclassification of 37Cen and CENPB-sat as SAT2pl. We therefore compared recently reported SAT2pl consensus sequences with the curated libraries using the same BLASTn approach. The RepBase SAT2pl consensus sequence was found to contain sequence derived from SAT2pl, CENPB-sat, and 37Cen. This consensus sequence was therefore removed from the repeat libraries. Other 2PI consensus sequences were retained because of the high sequence divergence observed for this repeat family. The resulting libraries were used as the final species-specific repeat libraries.

Following generation and curation of the species-specific repeat libraries, we performed genome-wide repeat annotation using RepeatMasker v4.2.3. For consistency, the same curated repeat library was used to annotate both individuals for each of the horse and donkey assemblies, respectively.

### Identification of satellite-based centromeric regions

To identify the location and estimate the length of the satellite-based centromeric arrays, we filtered the RepeatMasker .out files generated during genome annotation using a custom script in R called EquidRM_Parser. RepeatMasker annotations corresponding to known equid centromeric satellite repeats were retained, including 37Cen, SAT2pl, CENPB-sat, EC137, SatA, SatB, SatC, and SatD. Putative satellite arrays were initially identified by merging adjacent repeat annotations separated by a maximum of 100 kb, after which arrays <10 kb were excluded. This initial filtering identified between one and thirteen putative arrays per chromosome. Several chromosomes contained arrays composed exclusively of SatA or SAT2pl, which have not been reported to associate with CENP-A. Thus, we applied additional filtering to identify the primary satellite-based centromeric array. Arrays <200kb were excluded and remaining arrays separated by a maximum of 500 kb were merged to account for intervening transposable-element-rich regions between satellite arrays of different repeat identities, such as 37Cen and SAT2pl. This resulted in 1-3 satellite arrays identified per chromosome. The largest resulting array on each chromosome was designated as the putative satellite-based centromeric array; these each corresponded with the general location previously reported for the respective species (Li et al. 2026). The smaller arrays, which were typically enriched for SAT2pl, SatA, and/or SatB were considered secondary satellite arrays that may represent inactive or ancestral centromeric regions. We report satellite arrays analyzed in this paper as centromeres and subtelomeric arrays (for donkeys) in Supplemental Tables S2-S5.

### Evaluation of satellite-based centromere assembly

The high sequence similarity among satellite repeats makes centromeric regions difficult to assembly and can lead to gaps or collapse of repeat copies. As potential assembly errors could affect estimates of satellite array length, sequence organization, and alignability, we assessed the TB-T2T and EquAss-T2T satellite-based centromeric regions using NucFlag (v1.0.2) with ONT and HiFi read alignments. We aligned ONT reads from the mule to a combined reference containing the TB-T2T and EquAss-T2T assemblies as well as centromere-containing unplaced contigs (accessions listed in Supplemental Table S1). We generated read alignments with minimap2 (v2.28) (Li 2018) through the Snakemake-Aligner workflow (https://github.com/logsdon-lab/Snakemake-Aligner), with options -a -x lr:hq -s 4000 -y -I 8G. The workflow retained the MM, ML, and MN base modification tags for downstream methylation analyses. For PacBio HiFi reads, we used the existing assembly-specific alignment BAMs from the Equid T2T Resources data repository. We ran NucFlag separately on ONT and HiFi alignments, providing the reference FASTA and centromeric intervals in BED format corresponding to each alignment. The median proportion of assessed sequence with no issue flagged was 99.97% and 99.94% using ONT reads, and 99.90% and 97.06% using HiFi reads for the TB-T2T and EquAss-T2T, respectively (chromosome level summaries are in Supplemental Table S14). For comparisons between individuals within each species, we used the Mongolian horse and Dezhou donkey assemblies, both of which were generated using PacBio HiFi, ultra-long ONT, and Hi-C reads along with a trio-binning strategy (Yang et al. 2025; Liu et al. 2025). The combination of accurate HiFi reads and ultra-long ONT reads is well suited to resolving long repetitive regions, and the concordance of centromere position and repeat organization across individuals supports their use for comparative analyse, however our read-based assessment of the arrays was limited to TB-T2T and EquAss-T2T due to lack of availability of reads for the other assemblies. For the CDR analyses, we excluded candidate calls on EAS1 and EAS3 because potential assembly errors overlapped with dips in the methylation profiles.

### Visualization of repeat organization

We used the “position in query”, “matching repeat”, and orientation (+/C) columns in RepeatMasker .out files to visualize the organization of the repetitive arrays with R (R Core Team 2025) (v.4.5.2) and the ggplot2 package (Wickham 2016). We generated sequence self-identity heat maps of each centromeric region using ModDotPlot (Sweeten et al. 2024) (v0.9.0) using default parameters in static mode. The self-identity matrices were used as input for our structural perplexity analysis.

To standardize the windows and color gradient for use in Butterfly Plots, we also ran ModDotPlot in static mode with the following command: moddotplot static -f {fasta} -w 5000 -id 70.0 –breakpoints 70 72.7 75.5 78.2 80.9 83.6 86.4 89.1 91.8 94.5 97.3 100 –color “#313695” “#4575b4” “#74add1” “#abd9e9” “#e0f3f8” “#ffffbf” “#fee090” “#fdae61” “#f46d43” “#d73027” “#a50026”.

### Pairwise sequence alignment and identity

We performed a pairwise sequence alignment between centromeric regions from the Thoroughbred and Mongolian horse genomes and Burro (EquAss) and Dezhou donkey genomes using minimap2 (v.2.30) (Li 2018). The centromeric regions were extracted into separate fasta files from chromosome sequences based on centromeric boundaries identified above with 500 kbp extensions on both ends to extend into peri-centromeric non-satellite regions which were expected to be more similar between individuals and serve as alignment anchors. Alignments were generated as previously described (Logsdon et al. 2024). In brief, we used the following command: minimap2 -I 15G -K 8G -ax asm20 –secondary=no –eqx -s 2500 {ref.fasta} {query.fasta} with parameters previously optimized for highly repetitive centromeric regions (Logsdon et al. 2024). Alignments were generated in both directions, using each individual as the reference and query in separate analyses, and unmapped unmapped reads were excluded using SAMtools (v1.20) flag 4 (Li et al. 2009).

To quantify sequence alignability, we developed a custom Python pipeline that calculated the proportion of each reference region covered by the pairwise alignment. Reference alignment intervals were extracted from the BAM files and overlapping intervals were merged to avoid counting reference bases more than once. Overall sequence alignability was calculated as the number of aligned reference bases divided by the total length of the reference region, multiplied by 100. To assess repeat-sepcific alignability, we used RepeatMasker-derived annotations to partition each reference region into mutually exclusive repeat categories, including 37Cen, SAT2pl, EC137, CENPB-sat, SatA, SatB, SatC, SatD, other satellite repeats, other repetitive sequences, and non-annotated sequences. The percentage of each repeat category that aligned to the corresponding region in the other assembly was then calculated by dividing the number of aligned reference bases within that category by its total abundance in the reference.

To assess nucleotide sequence identity, we divided each reference region into non-overlapping 10 kbp windows and extracted matches, mismatches, insertions, and deletions from the extended CIGAR strings generated by minimap2 (--eqx). We calculated the overall mean sequence identity with the following formula: identity = (number of matches)/(number of matches + number of mismatches + number of insertion events + number of deletion events), multiplied by 100. This was also compared to a .bed file of RepeatMasker annotations for the relevant reference sequence to calculate sequence identity within different repeat categories.

For the donkey comparisons, sex chromosomes were excluded because EASX possesses a satellite-free centromere and the Y chromosome is represented only in the Dezhou assembly. Horse chromosome 11 was excluded from the satellite-based centromere comparisons because it possesses a satellite-free centromere.

### Structural variation visualization between centromeres

To visualize pairwise centromere alignments and assess large-scale variation, we used SVbyEye(Porubsky et al. 2025) (v0.99.0). Alignment files generated by minimap2 (v.2.30) in SAM format were converted to PAF using the sam2paf function from paftools. We then visualized these alignments in R (v.4.5.2) using the SVbyEye plotting function: plotMiro(paf.table = paf.table, binsize = 1000, color.palette = c(“+” = “azure3”, “-” = “orange”).

### CpG methylation profiling and identification of putative centromere dip regions

To determine CpG methylation profiles at horse and donkey centromeres, we used the ONT reads from the mule sequenced to generate TB-T2T and EquAss-T2T. Reads were aligned to the combined horse-donkey reference as described above, retaining the MM, ML, and MN base modification tags. We used modkit pileup (v0.6.4) to tabulate 5-methylcytosine (5mC) calls at reference CpGs within BED-defined centromeric regions and their flanks using the following command: modkit pileup {ONT.bam} {out.bed.gz} --reference {mule_combined.fa} --include-bed {centromeres.bed} --modified-bases 5mC --motif CG 0 --combine-strands --threads {#} --io-threads {#} --bgzf --log-filepath {out.log} and indexed the resulting BGZF-compressed bedMethyl files with tabix. We summarized per-CpG methylation in 5-kb windows using wab window (https://github.com/koisland/wab) with -w 5000 and -v 10 and visualized the resulting bedGraph profiles in R. We also used these as input for the input to the cdr_finder.py script from CDR-Finder (Mastrorosa et al. 2024a) to identify candidate centromere dip regions (CDRs). We inspected methylation profiles to refine candidate calls. Where multiple methylation minima occurred within 500 kb and lacked intervening methylation peaks, we treated them as a single putative CDR. Within broadly hypomethylation SatC arrays in EquAss-T2T, we recorded the narrower local dips separately from the broader intervals flagged by CDR-Finder. We calculated CDR length as the difference between the end and start coordinates of each retained interval.

### Local sequence identity within and outside putative centromere dip regions

We used ModDotPlot (v0.9.0) BEDPE format files generated above (5-kb bin size and 70% identity threshold) to estimate pairwise sequence identity among 5-kb bins within each centromeric region in TB-T2T and EquAss-T2T. Following an approach adapted from Gao et al. (2026), we calculated local sequence identity in 25-kb windows advanced in 5-kb steps. For each window of five consecutive bins, we averaged the identity estimates for three bin pairs separated by 15 or 20 kb (bins 1 and 4, 2 and 5, and 1 and 5). We calculated a window-level estimate only when all three scores were present in the ModDotPlot output.

We mapped window coordinates to the corresponding assemblies and intersected them with putative centromere dip regions (CDRs) and repeat annotations. We classified windows fully contained within a CDR if at least 80% of the window consisted of the satellite family hosting that CDR. We compared these windows with windows outside CDRs that met the same 80% threshold for the same family, considering those to be part of the active array. A third group comprised windows outside CDRs in which 80% of the sequence consisted of other centromeric satellite families. We excluded windows that crossed CDR boundaries from these comparisons.

For each chromosome, we calculated the median local sequence identity of eligible windows in each group. Within each assembly, we compared groups using two-sided paired *t*-tests on the chromosome-level medians, including chromosomes with values in both groups for each comparison. We adjusted the three pairwise *P* values within each assembly using Holm’s method.

### Spectral analyses of centromere variation and organisation – structural perplexity

Current available approaches to compare sequence structural organization depend on the explicit estimation of sequence alignments, limiting the comparison of different centromeres to those of closely related species sharing similar repetitive sequences. Extensive turnover in repeats precludes this approach in diverse equids. We therefore decided to develop a method to compare overall structural organization between more distantly related lineages in which the identity of repeats and their organization is widely divergent and sequences themselves are not directly alignable. To this end, we leverage estimated self-identity heatmaps ***M*** (which can be estimated by tools including StainedGlass and ModDotPlot (Vollger et al. 2022; Sweeten et al. 2024), which are already widely appreciated for permitting the visual appraisal of distinct structural layers and organizational motifs at the centromere. We subject the self-similar matrix ***M*** to eigendecomposition; ***M*** = ***V*Λ*V***′, where ***V*** is a set of column vectors to be estimated and **Λ** is a diagonal matrix of the variance in ***M***, which can be explained by each column in ***V***. The vector of eigenvalues found for each ***M*** constitutes its “eigen-spectrum”. Previous work establishes that, although eigen-spectra are non-unique, they possess a remarkable utility in clustering analysis (e.g. see an example comparing diverse manifolds in Reuter et al. 2006).

Once found, the eigen-spectra of an arbitrarily large number of sequences can be stacked as rows to form a matrix ***X***; ***X****_i_* = {*λ_i_*_1_, *λ_i_*_2_. . . *λ_iτ_*}. Where {*λ_i_*} is the set of eigenvalues found in self-similarity matrix estimated for the *i_t_*_ℎ_ centromere, and *τ* represents some truncation to be decided (Fig. 5B). A truncation is implicit firstly because differences in sequence lengths and resolutions mean that eigen-spectra are themselves different lengths; |{*λ_n_*}|*_n_*_∈*i*_ ≠ |{*λ_m_*}|*_m_*_∈j_. However, more pressingly, signal-to-noise ratios deteriorate towards higher eigenvectors and approach Gaussian noise (Davis and Kahan 1970). Indeed, higher eigenvalues may even be negative. It should be anticipated that an appropriate truncation is less than the maximum possible truncation; *τ* < min(|{*λ_i_*}|). First, we estimated a proxy of overall structural heterogeneity as the perplexity (exponential of the Shannon entropy, Fig. 5C) of the eigenvalues associated with **V**_1:τ_, where τ represents a truncation that omits higher-frequency eigenvectors; 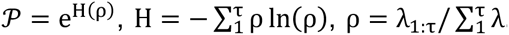. Note that the appropriate truncation should be expected to be lower than the truncation imposed in the construction of **X**. Here, we choose τ = 5, informed by our observation that the total number of structurally significant repeat species in any individual equid centromere is routinely under 5.

We note that centromeres with the same number of layers may have different estimated structural perplexities if the layers in one centromere are more disordered, uneven, or possess different internal structure to each other, influencing their eigen-spectrum. Perplexity can hence be treated as an overall surrogate of structural complexity and contains information beyond the integer number of independent layers of self-similar sequence.

Next, for the purposes of producing PCA (Fig. 5D-F) we choose *τ* = 10, a larger truncation point as PCA is a dimensionality reduction technique, allowing us to conservatively supply excess original dimensions. We decided on 10 after visually appraised the entire eigenspectrum and concluding that we can identify patterns with this truncation. That is, we expect that fewer than ten axes are sufficient to appraise prevailing variety in equid centromere structure and anticipate that the information to derive these axes can be found in the first ten eigenvalues across all available eigen-spectra.

Patterns of overall structural similarity between different centromere sequences (for example, whether centromere sequence structure is explained by chromosome morphology) are then discovered by performing singular value decomposition (PCA – principal component analysis); ln(***X***) = ***U*Σ*R***′, where ***R*** is a rotation matrix to be estimated, **Σ** is a diagonal scaling matrix that connotes the importance of each axis in ***R*** and ***U*** is a projection onto the rotated coordinate system. Note our decision to log-transform ***X*** prior to decomposition to account for difference in scale of the eigen values. The lowest principal axes, explaining the most variance, then provide a distillation of the relative similarity in repetitive structural patterns present across a collection of different self-similarity matrices. This allows us to visualize how structural properties of centromeres differ by both chromosome morphology and species – by way of cluster analysis.

## Software availability

Software tools and packages used in this study are described in the relevant Methods subsections, with version numbers and citations. Custom Python and R scripts used to process repeat annotations, quantify centromeric sequence identity and structural perplexity, summarize CpG methylation, and generate figures are available upon request.

## Data Access

This study analyzed publicly available genome assemblies and sequencing data. The accessions for the assemblies and unincorporated contigs analyzed are provided in Supplemental Table S1. The Oxford Nanopore sequencing data used for CpG methylation and assembly validation analyses are available through NCBI Sequence Read Archive under BioProject PRJNA1136960. The PacBio HiFi reads from the mule, aligned separately to the TB-T2T and EquAss-T2T_v2 assemblies, were downloaded as BAM files from the University of Kentucky’s EquidT2T Resources page.

## Acknowledgements

This study was funded by the Harry M. Zweig Memorial Fund for Equine Research (A.D.) and training was supported by Cornell Center for Vertebrate Genomics (A.M.M. and A.D.) and National Institutes of Health T32GM150453-02 and 1F30HD121356-01 (A.M.M.). We greatly appreciate the technical support provided by Donald Miller. We are also grateful to Andrew G. Clark for providing feedback on the manuscript and to Keith Oshima for advice on bioinformatic analyses.

## Author Contributions

A.M.M. contributed to funding acquisition, study conceptualization and design, data analysis, interpretation, visualization, writing the original draft, and reviewing and editing. A.O. contributed to study conceptualization and design, data analysis, interpretation, visualization, writing the original draft, and reviewing and editing. G.K. was responsible for data analysis and visualization and reviewing and editing. G.A.L. helped with study conceptualization and design, provided key academic insight, and reviewed and edited the manuscript. A.M.dM contributed to supervision and review and editing. A.D. was responsible for funding acquisition, study conceptualization and design, project administration, supervision, interpretation, and reviewing and editing.

