## Supplemental Figures S1-S27 for "Comparative genomics of centromere organization and variation in horse and donkey"

McKane et al.

### Table of Contents

Supplemental figures S1-S27

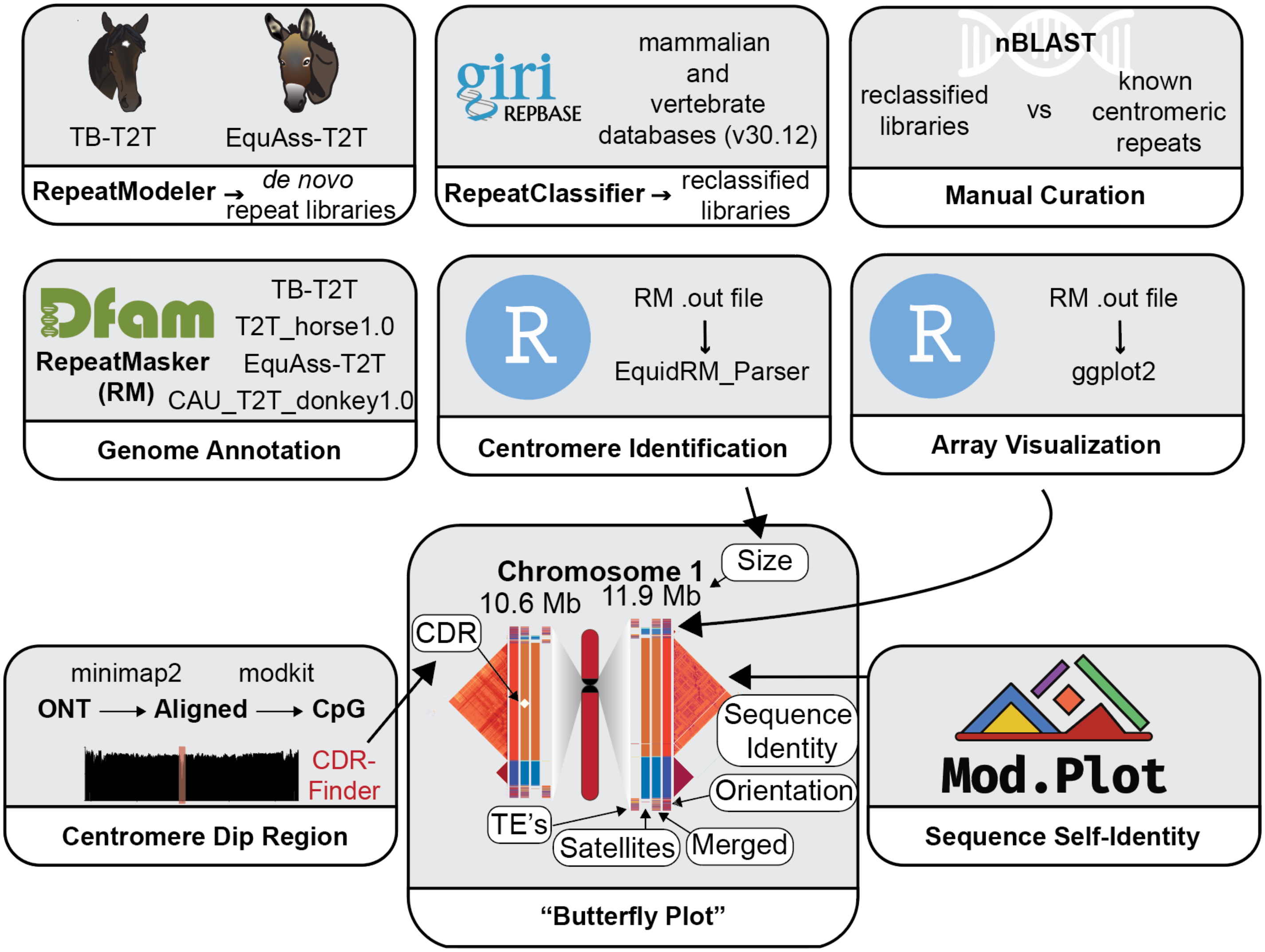


**Supplemental Figure S1: Pipeline for Generating Butterfly Plots for Equid Satellite-based Centromeres.** Schematic overview of the computational workflow used to characterize and visualize centromeric repeat composition and organization across equid telomere-to-telomere (T2T) genome assemblies. Species-specific repeat libraries were generated using RepeatModeler, supplemented with known equid centromeric satellite sequences, and manually curated before genome annotation with RepeatMasker (RM). Repeat annotations were subsequently parsed to identify putative centromeric satellite arrays and characterize their repeat composition and distribution. Centromeric regions were visualized using integrated butterfly plots combining repeat annotations with ModDotPlot sequence self-identity heatmaps facilitating comparisons of repeat organization and internal sequence similarity across assemblies. CDR-Finder (Mastrorosa et al. 2024) was used to query CpG methylation for putative centromere dip regions in the TB-T2T and EquAss-T2T, for whom methylation information was available via ONT sequences. ONT, Oxford Nanopore Technologies; TE, transposable element; CDR, centromere dip region.

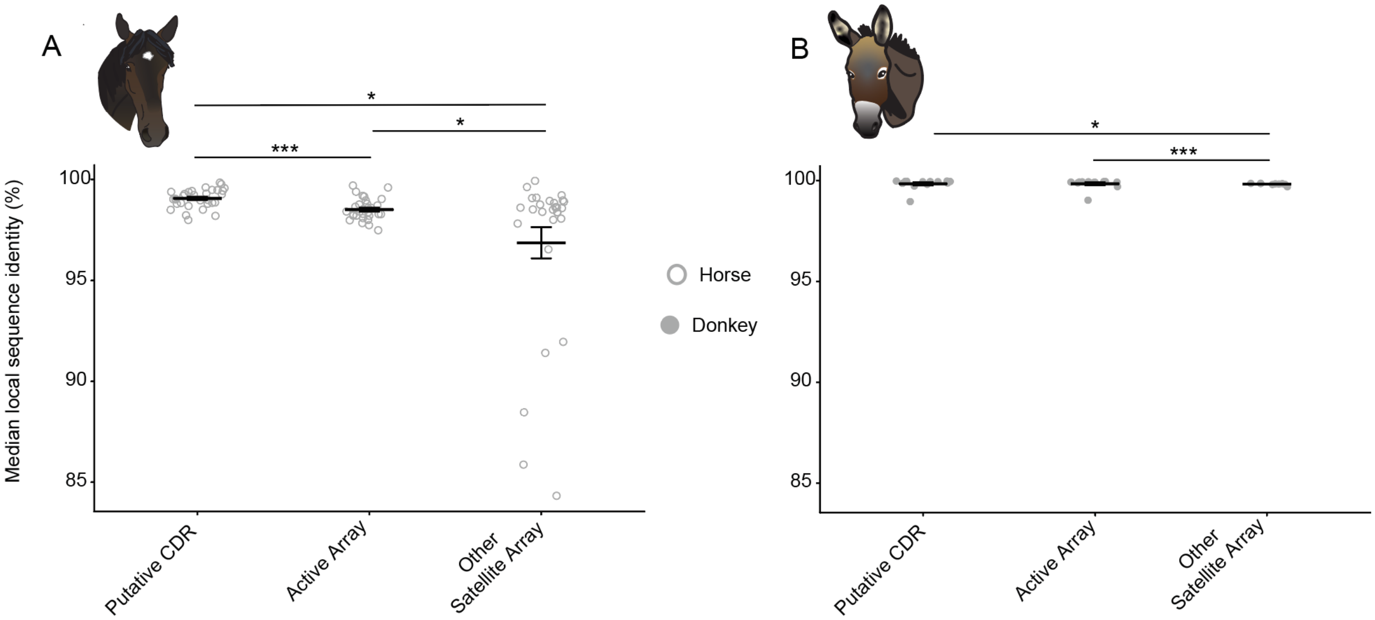


**Supplemental Figure S2: Variation in local sequence identity at horse and donkey centromeres.** (A, B) Comparison of median sequence identity in (A) TB-T2T and (B) EquAss-T2T sequences within the putative CDRs versus those comprising the active satellite array and other satellites making up the overall satellite-based centromere region. Points represent chromosome medians, and bars show means ± SEM. Two-sided paired *t*-tests used chromosomes with values in both groups for each comparison. *P* values were Holm-adjusted across the three comparisons within each assembly (*$P < 0.05$, ***$P < 0.001$).

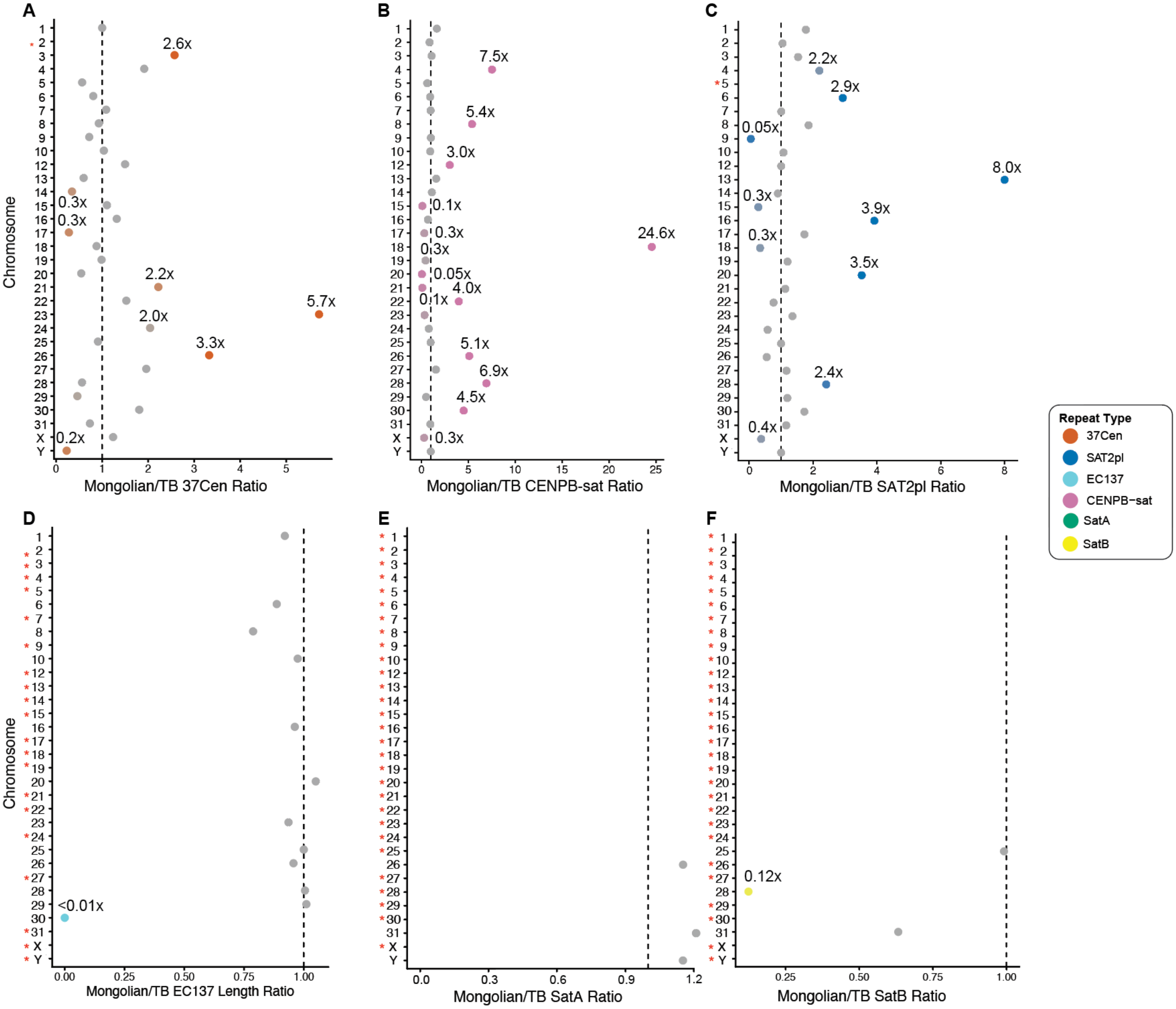


**Supplemental Figure S3: Ratio plots of the abundance of each type of satellite in the Mongolian centromere regions compared to the TB centromere regions.** (A) 37Cen, (B) CENPB-sat, (C) SAT2pl, (D) EC137, (E) SatA, and (F) SatB. Differences greater than 2-fold, indicated by ratios below 0.5x or greater than 2.0x are indicated. Red asterisks indicate centromere regions in which TB and/or Mongolian did not contain the repeat, so no ratio could be calculated. This was most prevalent for EC137, SatA, and SaB which also had ratios closest to one for most centromeres possessing the repeat.

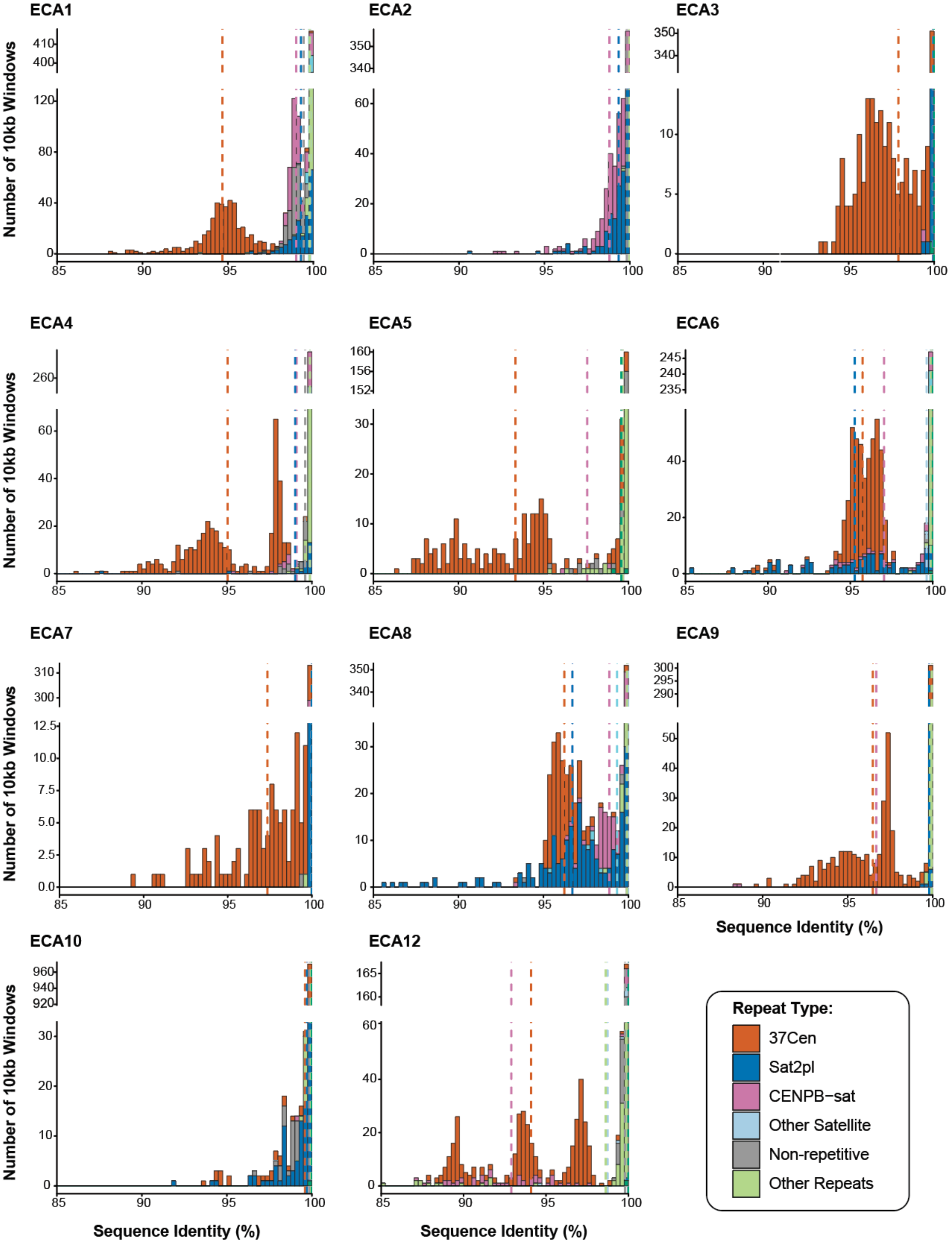


**Supplemental Figure S4: Histograms of nucleotide identity in centromeric regions of horse chromosomes.** Per-chromosome distribution of sequence identities for different repeat types from complete contig alignments between centromeric regions of ECA1-12 in the TB-T2T and Mongolian genomes. The satellite categories (37Cen, CENPB-sat, EC137, SAT2pl and Other Satellite) as well as non-satellite portions were assessed separately. ECA13-23 and 24-Y are presented in Supplemental figures S5 and S6, respectively.

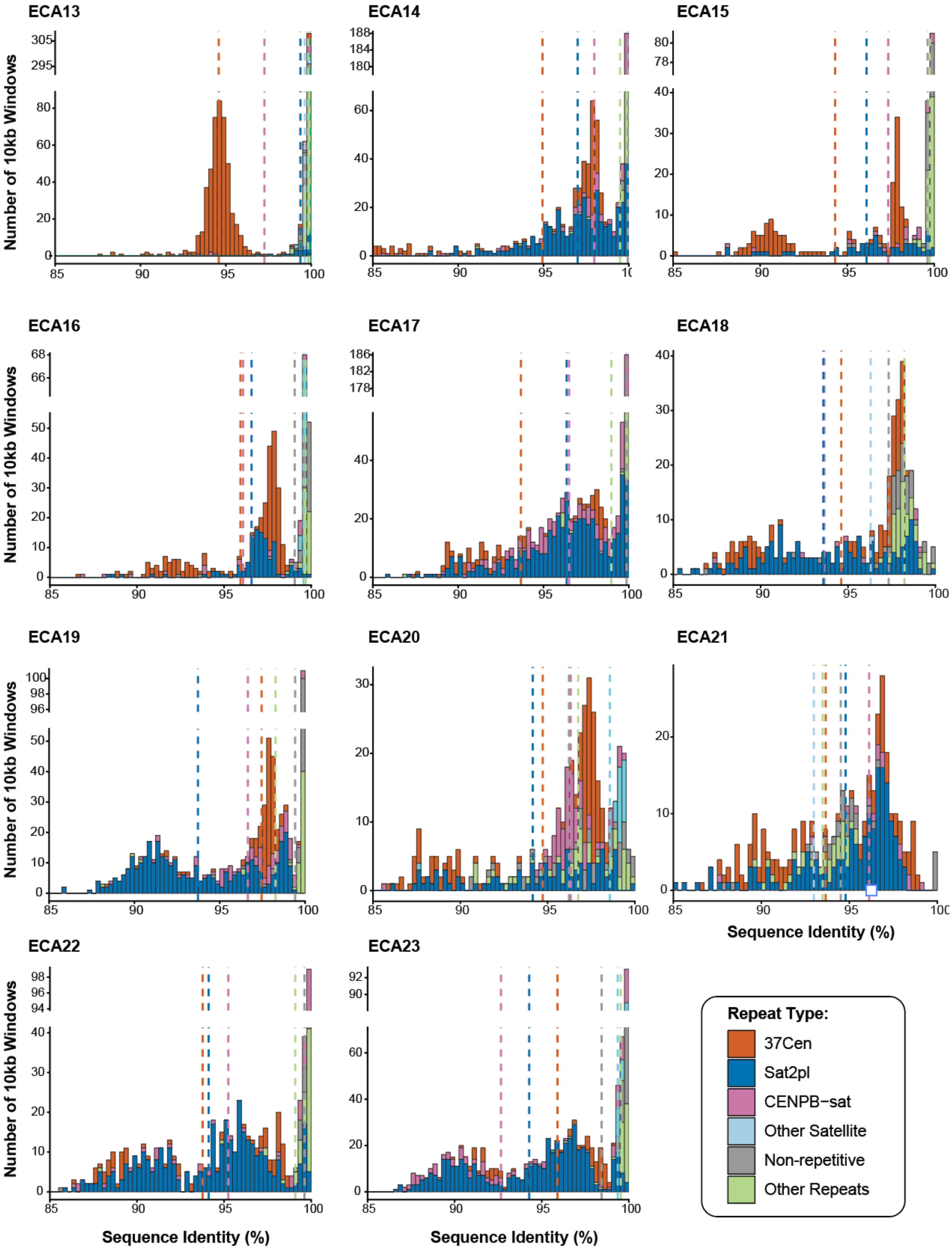

**Supplemental Figure S5: Additional histograms of nucleotide identity in centromeric regions of horse chromosomes** ECA13-23 in the TB-T2T and Mongolian genomes.

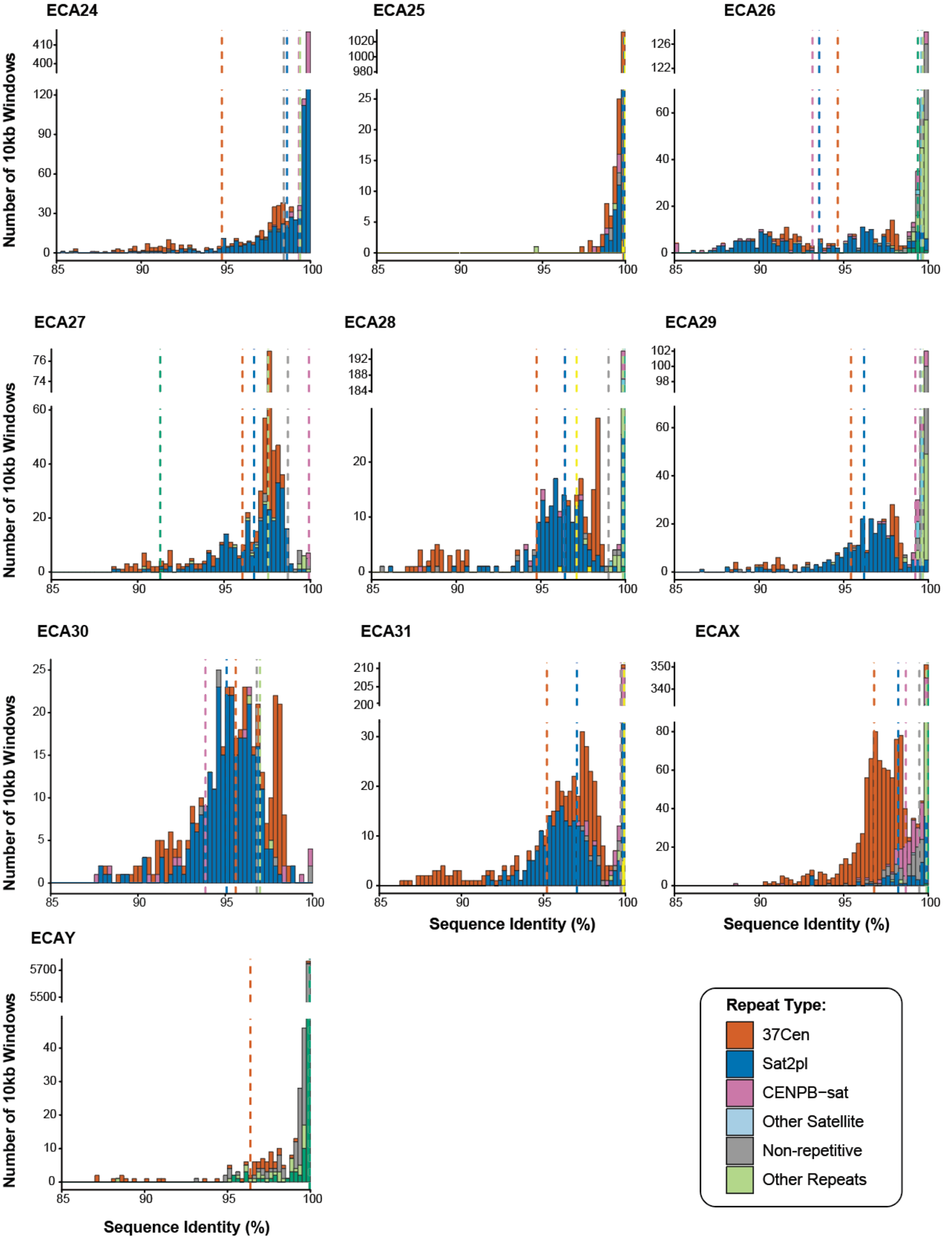

**Supplemental Figure S6: Additional histograms of nucleotide identity in centromeric regions of horse chromosomes.** ECA24-31, X, and Y in the TB-T2T and Mongolian genomes.

.

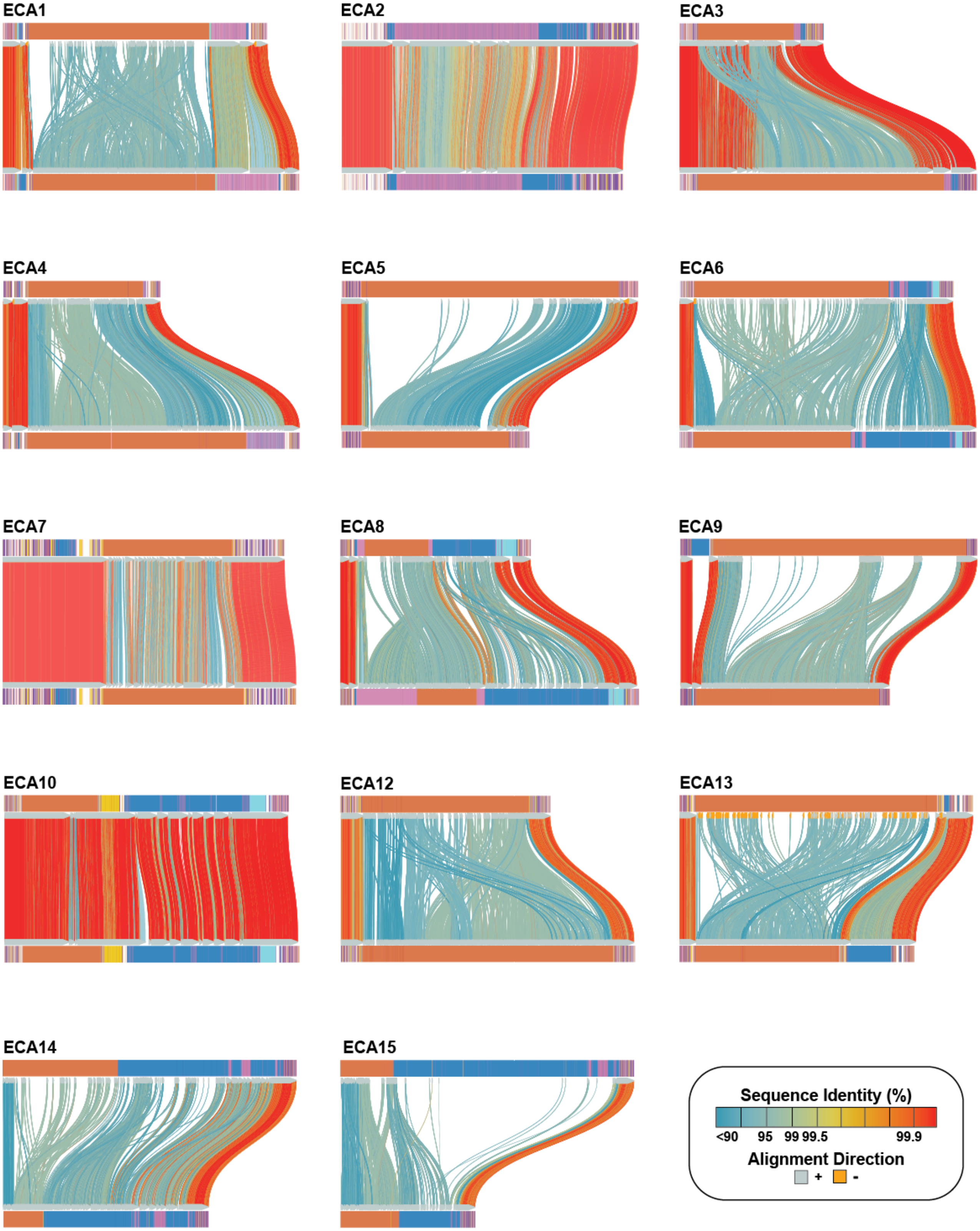

**Supplemental Figure S7: Visualization of structural variation between TB and Mongolian centromeres**. SVbyEye plots for chromosomes ECA1-14. Syntenic regions are connected between the TB (top) sequence and Mongolian (bottom) via lines and ribbons color coded by the sequence identity of that region.

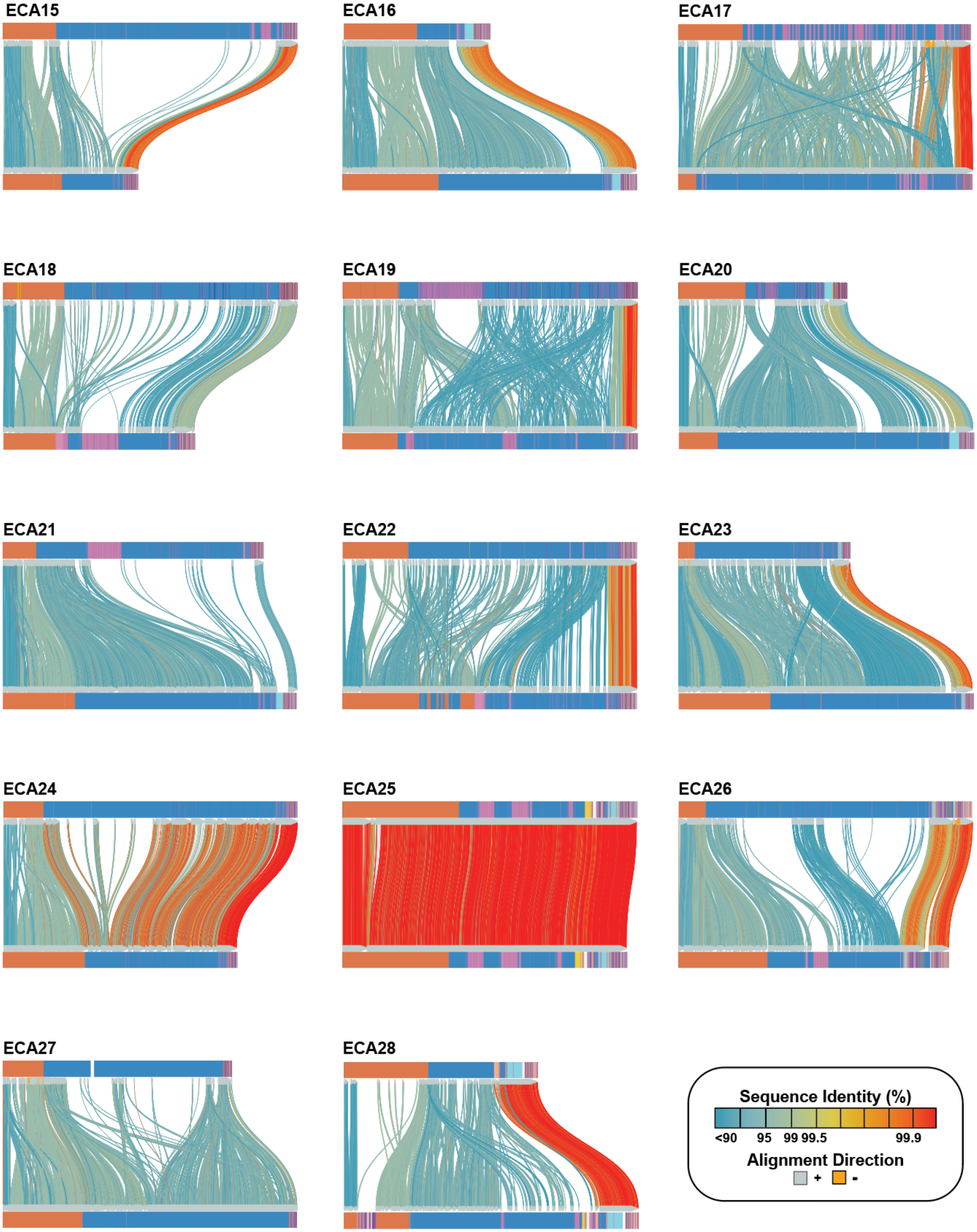

**Supplemental Figure S8: Additional SVbyEye visualizations of structural variation between TB (top) and Mongolian (bottom) horse centromeres**. ECA15-28

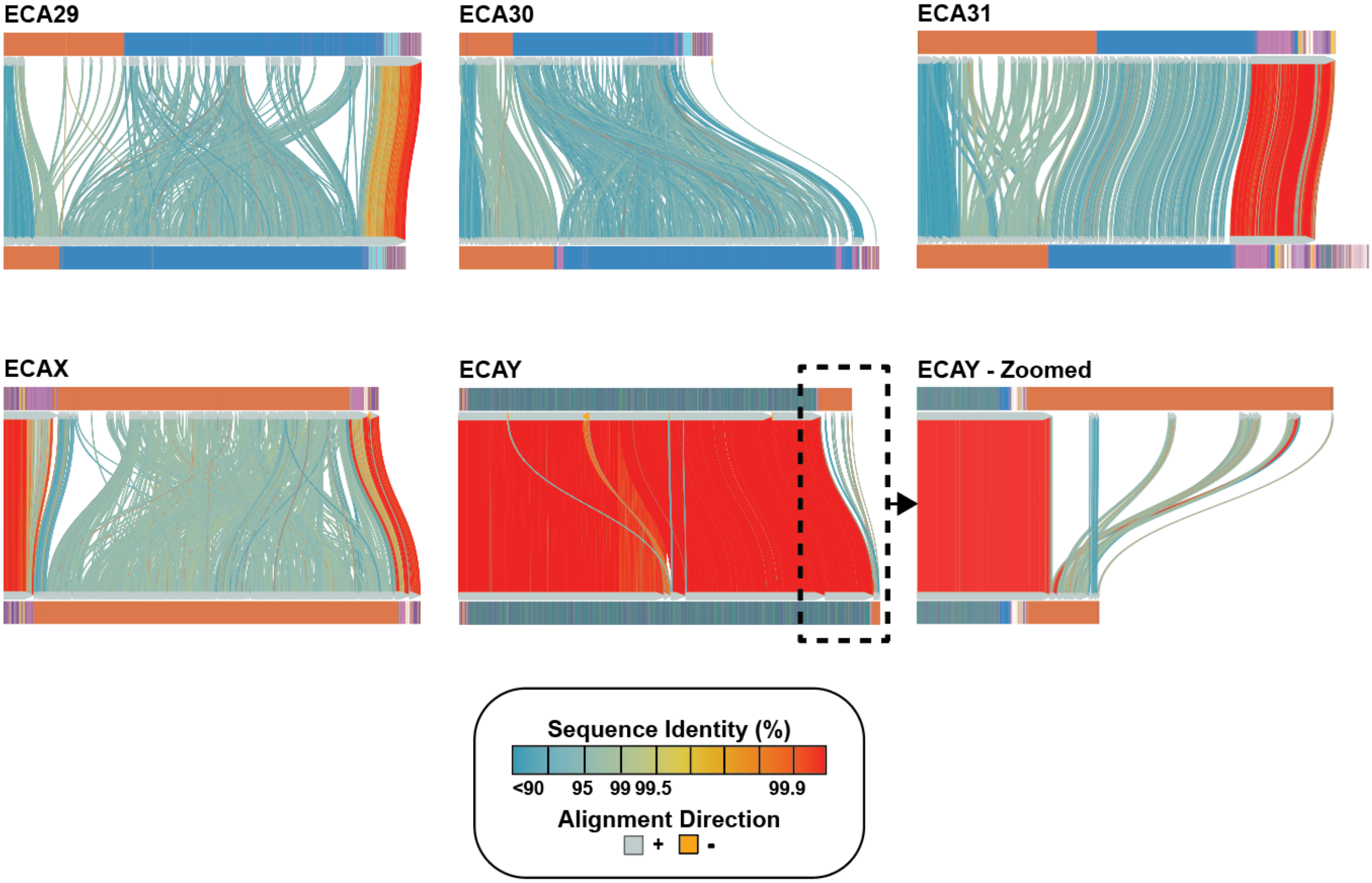


**Supplemental Figure S9: Additional SVbyEye visualizations of structural variation between TB (top) and Mongolian (bottom) horse centromeres**. ECA29-31, X, and Y.

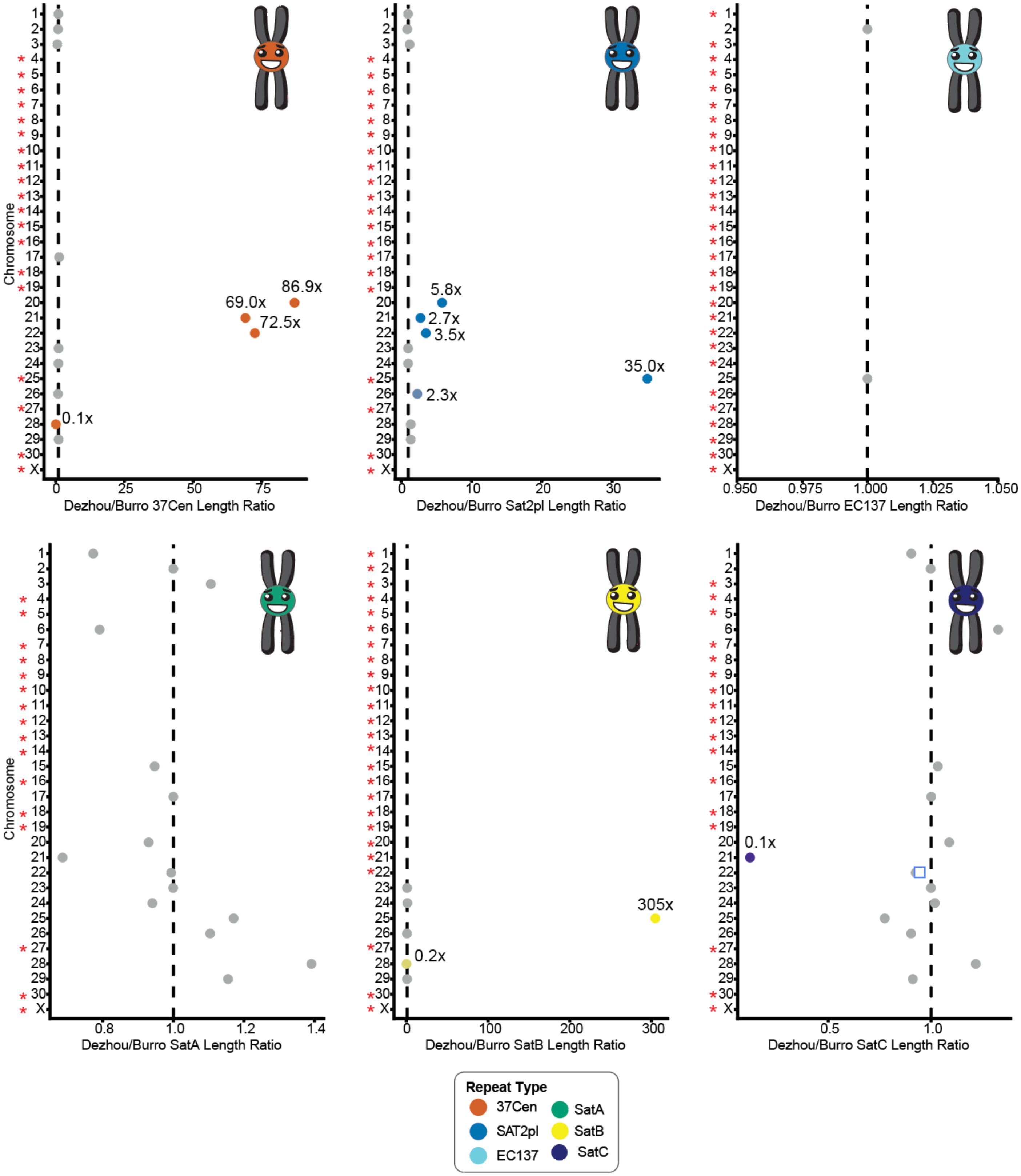



**Supplemental Figure S10: Ratio plots of the abundance of each type of satellite in the Dezhou centromere regions compared to the respective Burro regions**. These comparisons include 37Cen, SAT2pl, EC137, SatA, SatB, and SatC. Differences greater than 2-fold, measured as ratios below 0.5x or greater than 2.0x are indicated with labels and color. Red asterisks indicate centromere regions in which Burro and/or Dezhou did not contain the repeat, so no ratio could be calculated. This was more prevalent across all repeat types compared to the horse, largely reflecting the abundance of satellite-free centromeres in the donkey.

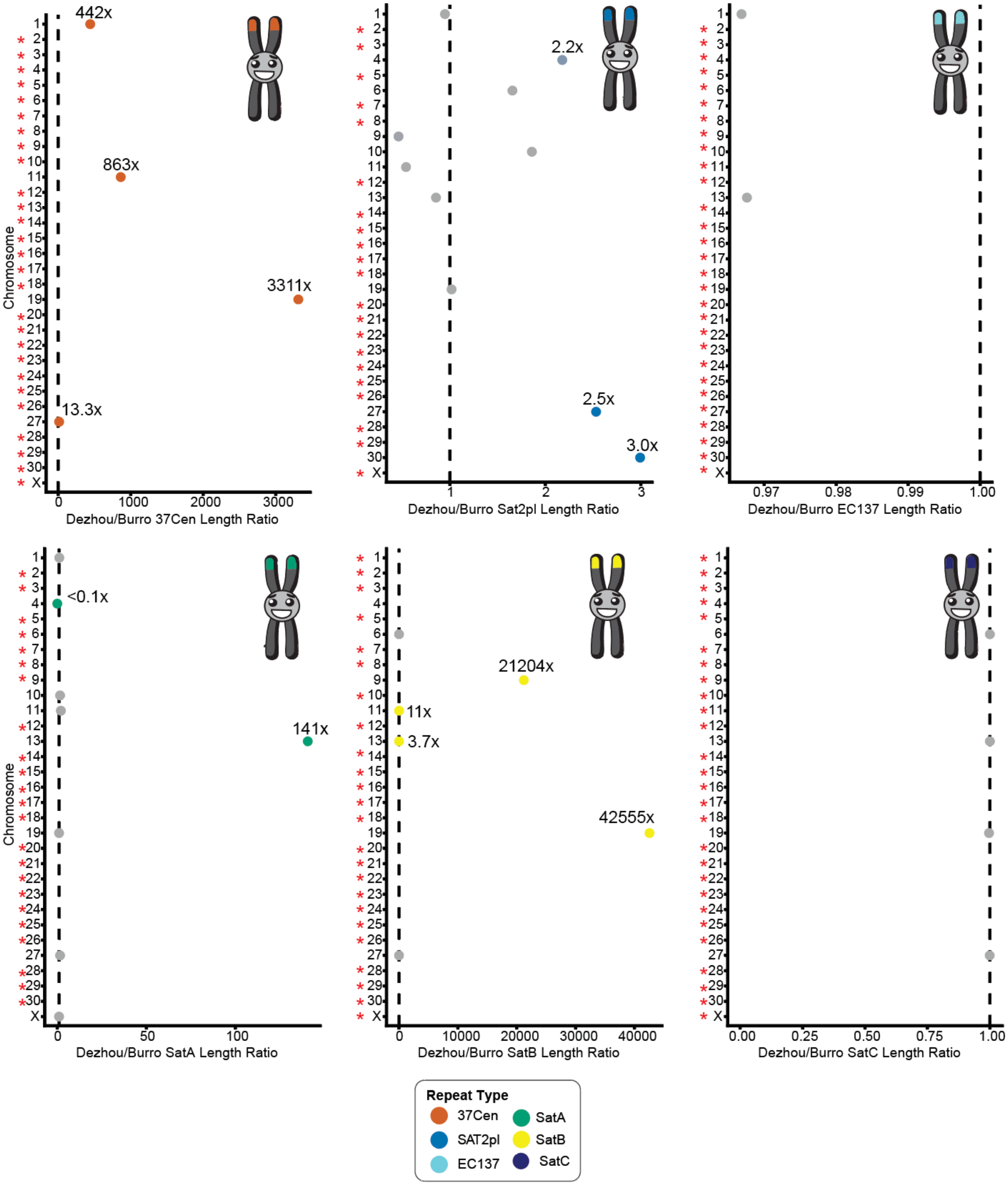


**Supplemental Figure S11: Ratio plots of the abundance of each type of satellite in the Dezhou subtelomeric regions compared to the respective Burro regions**. These comparisons include 37Cen,

SAT2pl, EC137, SatA, SatB, and SatC. Differences greater than 2-fold, measured as ratios below 0.5x or greater than 2.0x are indicated with labels and color. Red asterisks indicate centromere regions in which Burro and/or Dezhou did not contain the repeat, so no ratio could be calculated. This was more prevalent across all repeat types compared to the horse, largely reflecting the abundance of satellite-free centromeres in the donkey.

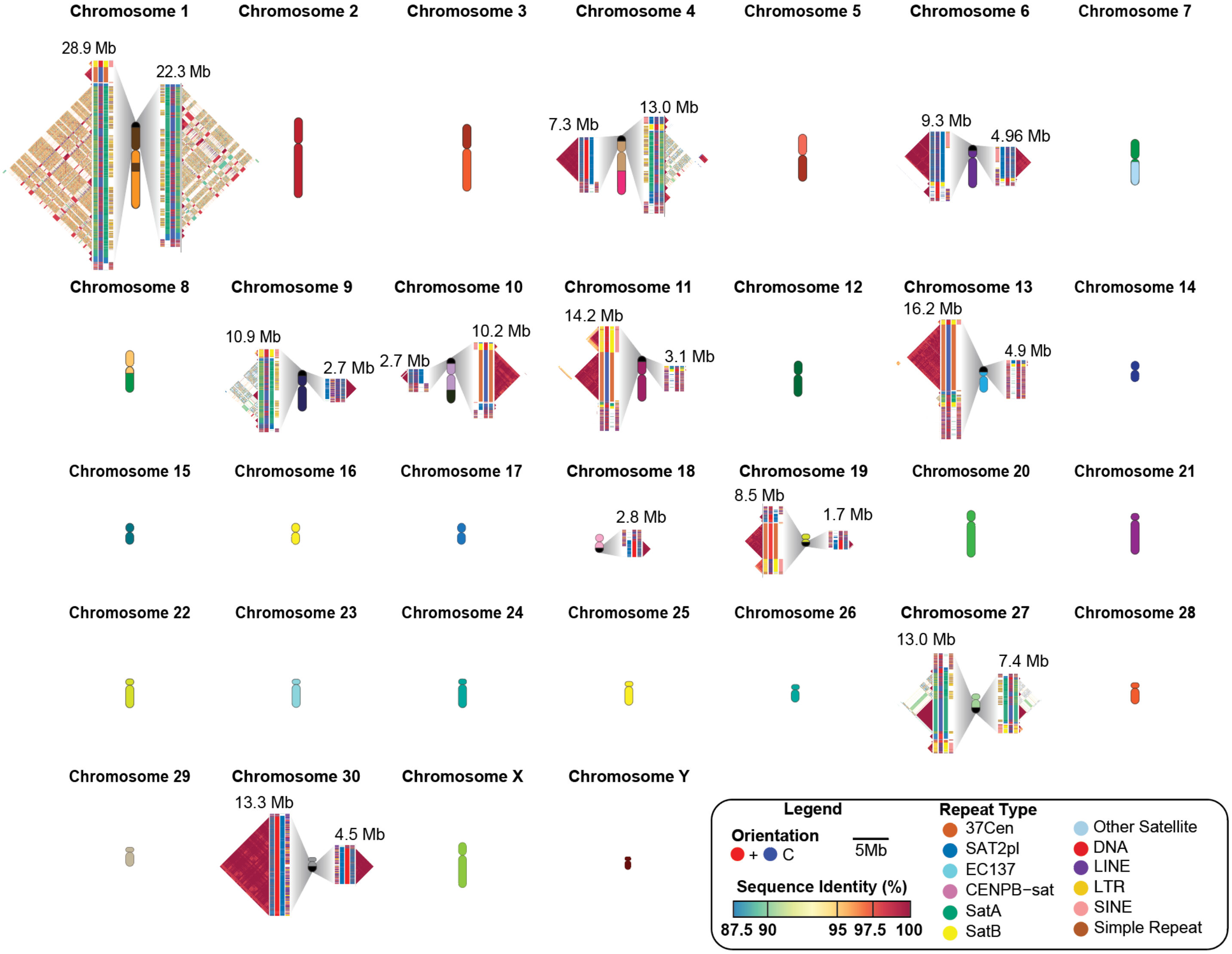


**Supplemental Figure S12: Comparison of Sub-telomeric Satellite Arrays in Two Donkey Genomes:** Burro (EquAss-T2T) and Dezhou (CAU_T2T_donkey1.0) genomes both possess non-centromeric, sub-telomeric satellite arrays at 11 and 10 chromosomes, respectively. Their composition varies greatly in length and composition. The Burro arrays are shown on the right and the Dezhou on the left. The length of the satellite arrays are indicated, and the colored bar tracks show TE content, satellite organization, total repeat content, and sequence orientation from closest to the chromosome outwards. Self-identity heatmaps generated by ModDotPlot are also shown.

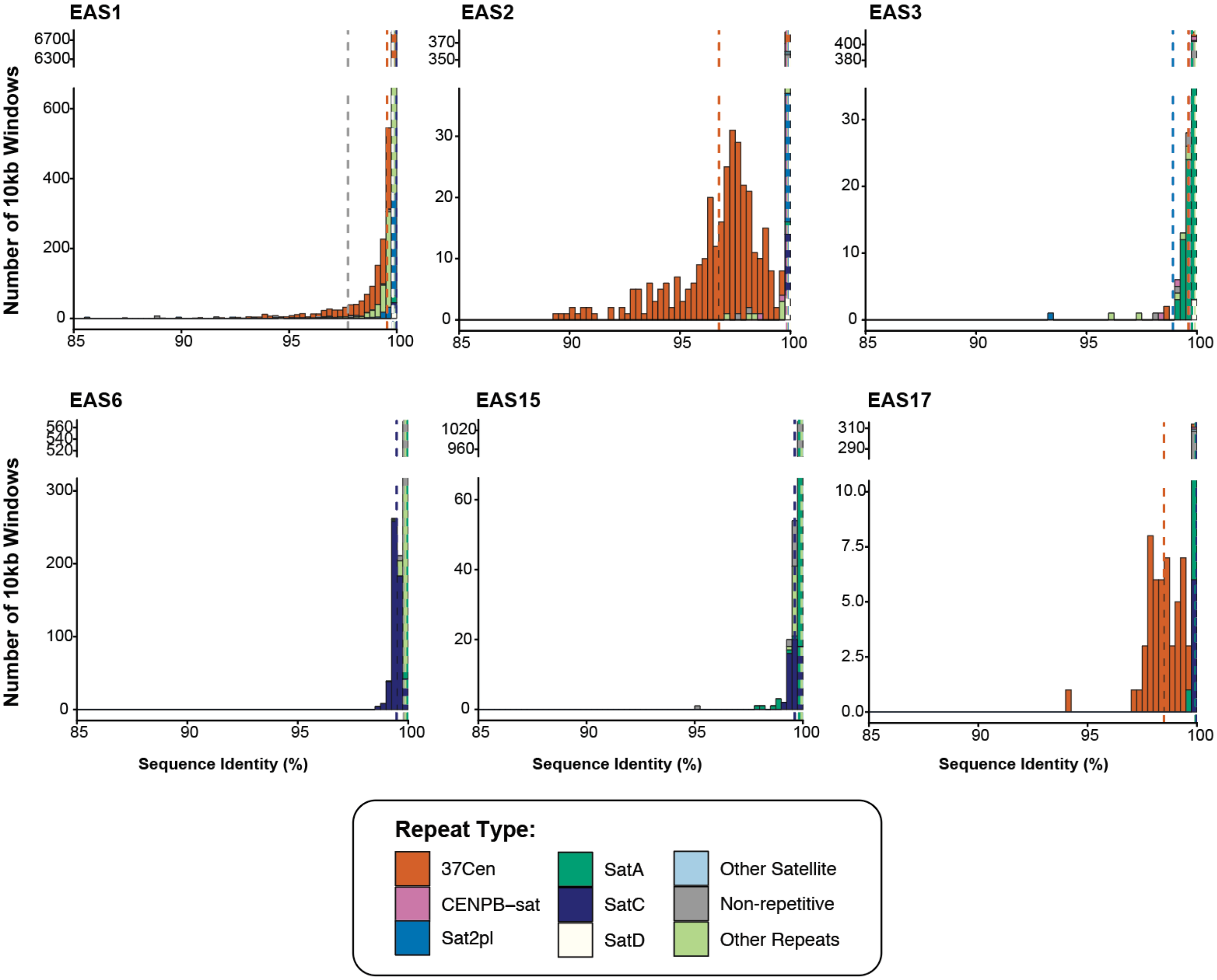


**Supplemental Figure S13: Histograms of nucleotide identity in (sub)metacentric centromeric regions of donkey chromosomes.** Histograms showing the per-chromosome distribution of sequence identities from complete contig alignments between (sub)meteacentric centromeric regions of chromosomes 1-17 in the Burro and Dezhou genomes. The satellite categories (37Cen, CENPB-sat, EC137, SAT2pl, SatA, SatB, SatC, SatD, and Other Satellite) as well as non-satellite portions were assessed separately. Unlike the horse, the largest distribution of identities was revealed in 37Cen rather than SAT2pl.The mean for each category is shown as vertical dashed lines. Additional acrocentric centromere analyses are presented in Supplemental Figure S14.

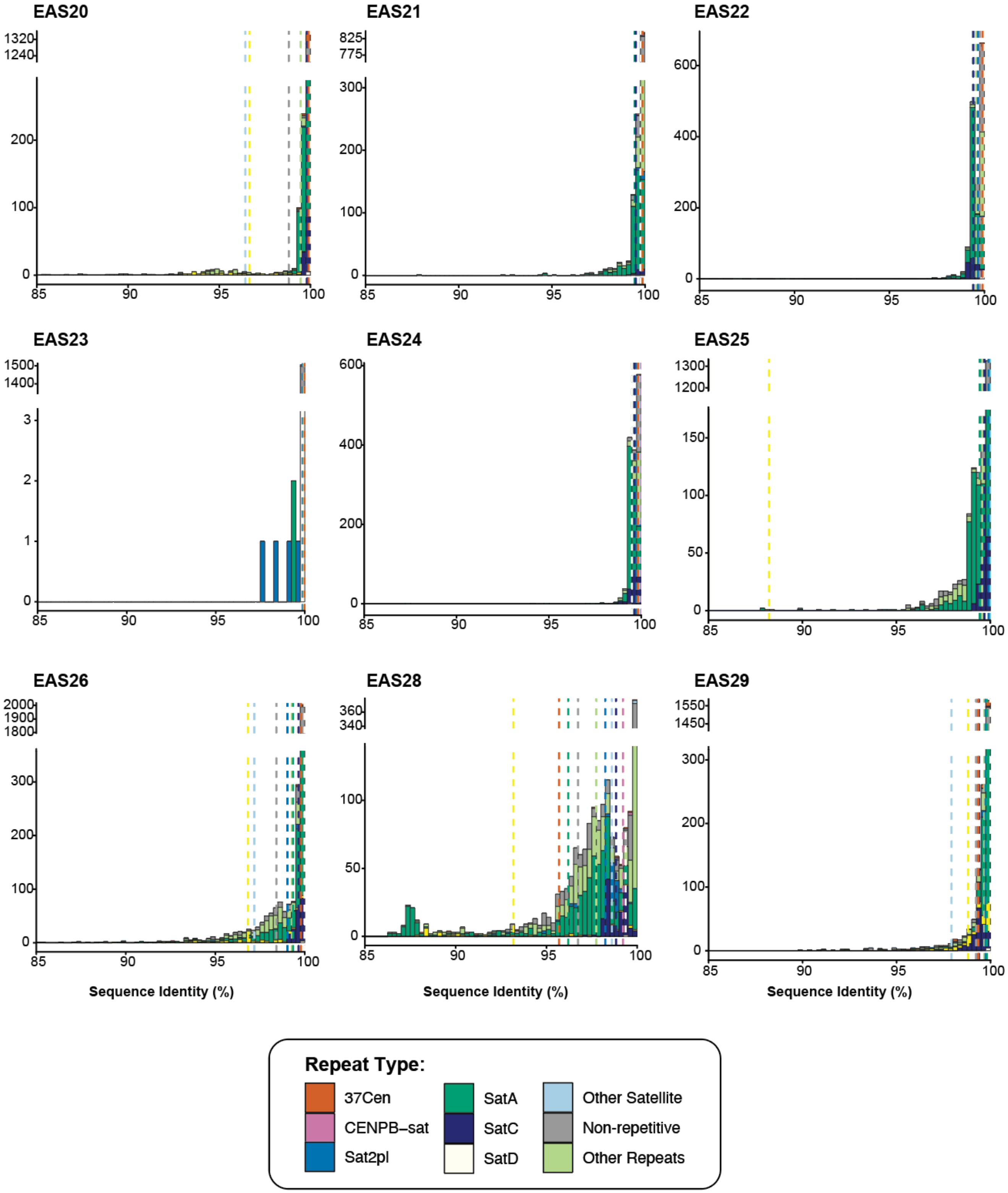


**Supplemental Figure S14: Additional histograms of nucleotide identity in acrocentric centromeric regions of donkey chromosomes 20-29.** Histograms showing the per-chromosome distribution of sequence identities from complete contig alignments between centromeric regions of chromosomes 20-29 in the Burro and Dezhou genomes.

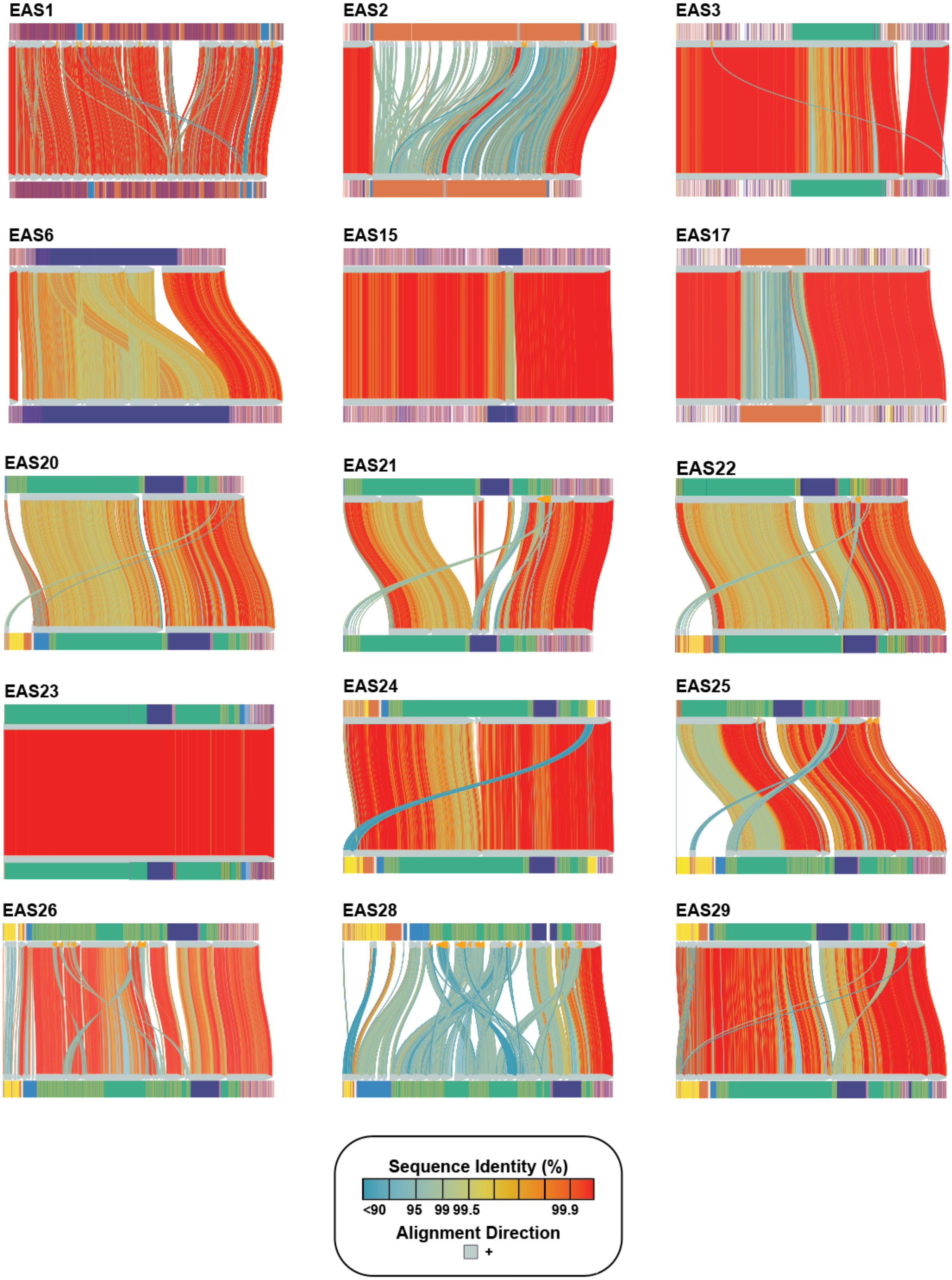


**Supplemental Figure S15 Visualization of structural variation between Burro and Dezhou centromeres:** Structural variation visualized between pairwise comparisons of Burro and Dezhou centromeres. Syntenic regions are connected between the Burro (top) sequence and Dezhou (bottom) via lines and ribbons color coded by the sequence identity of that region.

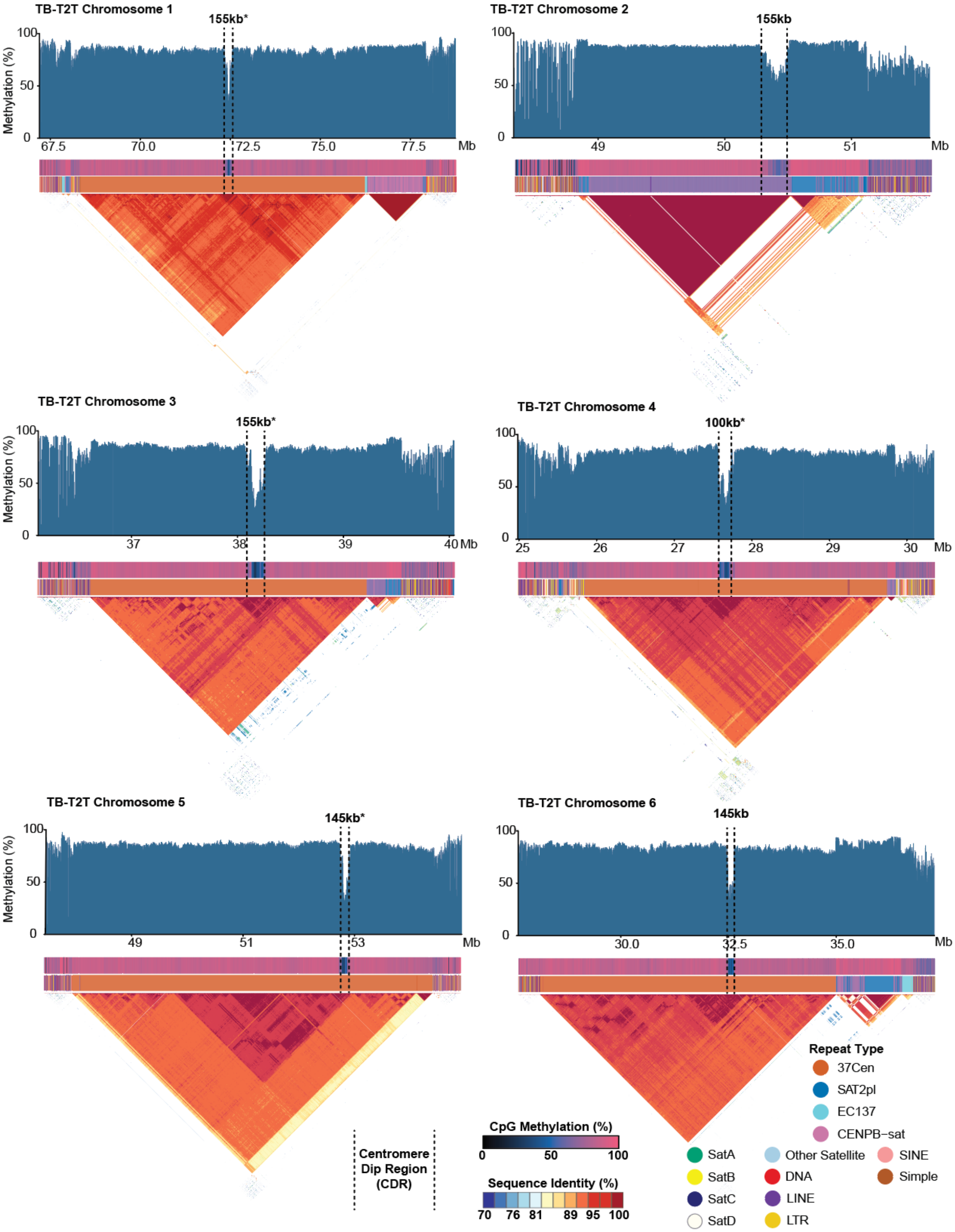



**Supplemental Figure S16: Centromere Dip Regions in TB-T2T Assembly Chromosomes 1-6.** The ONT-derived methylation profiles are shown for each chromosome as a bar plot and as a heatmap, with the

centromere dip region (CDR) outlined with dashed lines and its size indicated above. Asterisks indicate regions with multiple methylation minima, whose coordinates and lengths are reported in Supplemental Table S13.

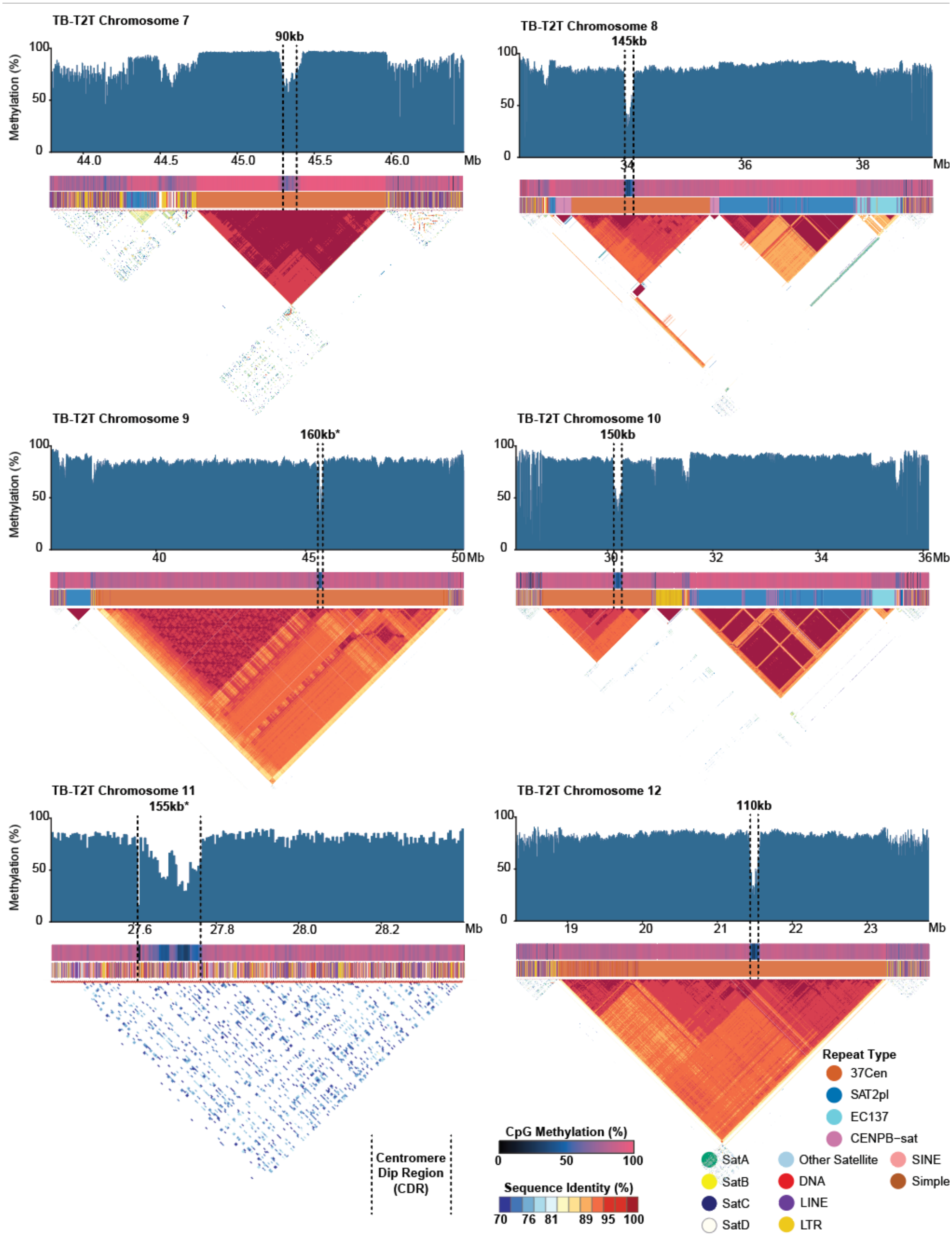

**Supplemental Figure S17: Centromere Dip Regions in TB-T2T Assembly Chromosomes 7-12.** The ONT-derived methylation profiles are shown for each chromosome as a bar plot and as a heatmap, with the centromere dip region (CDR) outlined with dashed lines and its size indicated above. Asterisks indicate regions with multiple methylation minima, whose coordinates and lengths are reported in Supplemental Table S13.

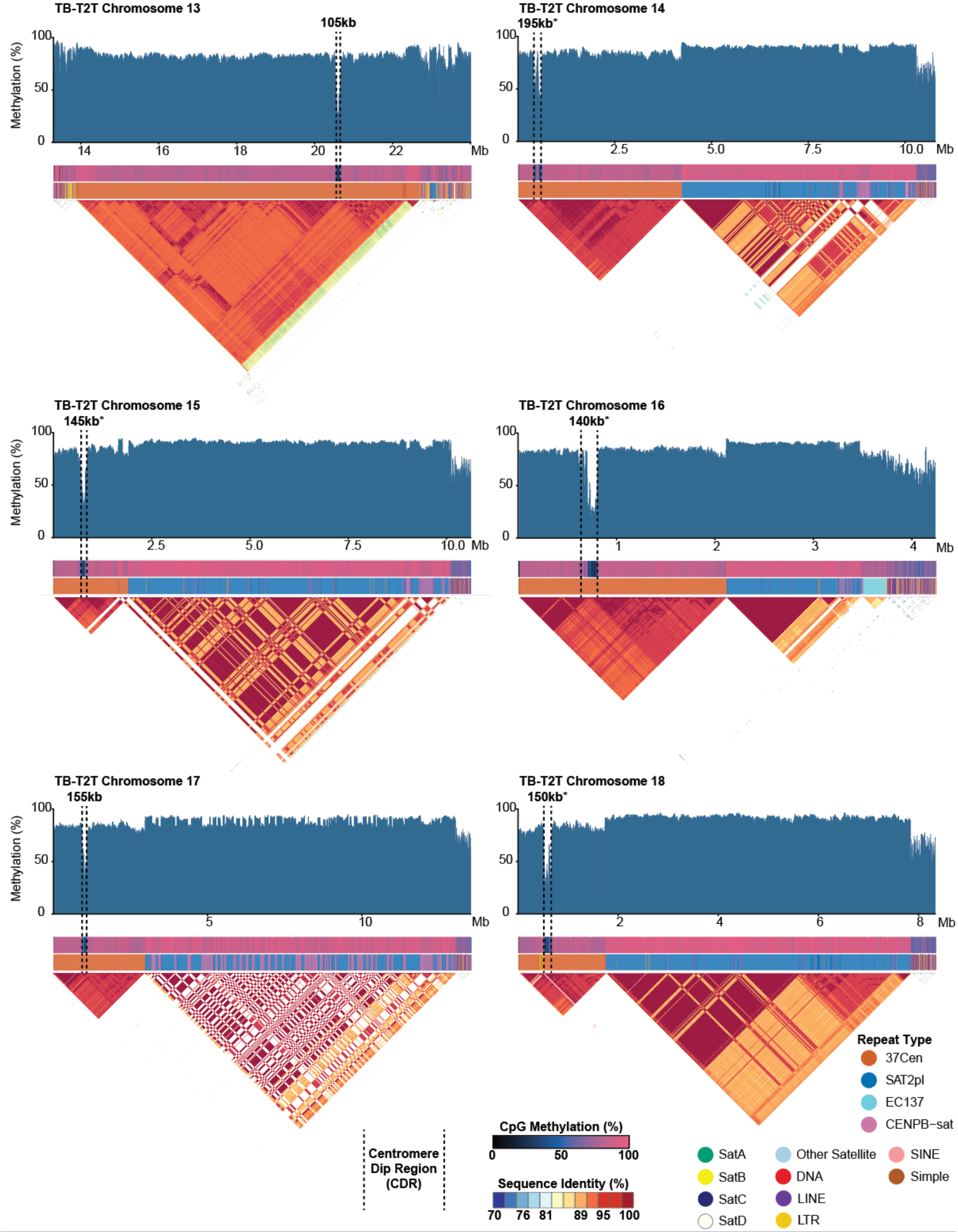



**Supplemental Figure S18: Centromere Dip Regions in TB-T2T Assembly Chromosomes 13-18.** The ONT-derived methylation profiles are shown for each chromosome as a bar plot and as a heatmap, with the

centromere dip region (CDR) outlined with dashed lines and its size indicated above. Asterisks indicate regions with multiple methylation minima, whose coordinates and lengths are reported in Supplemental Table S13.

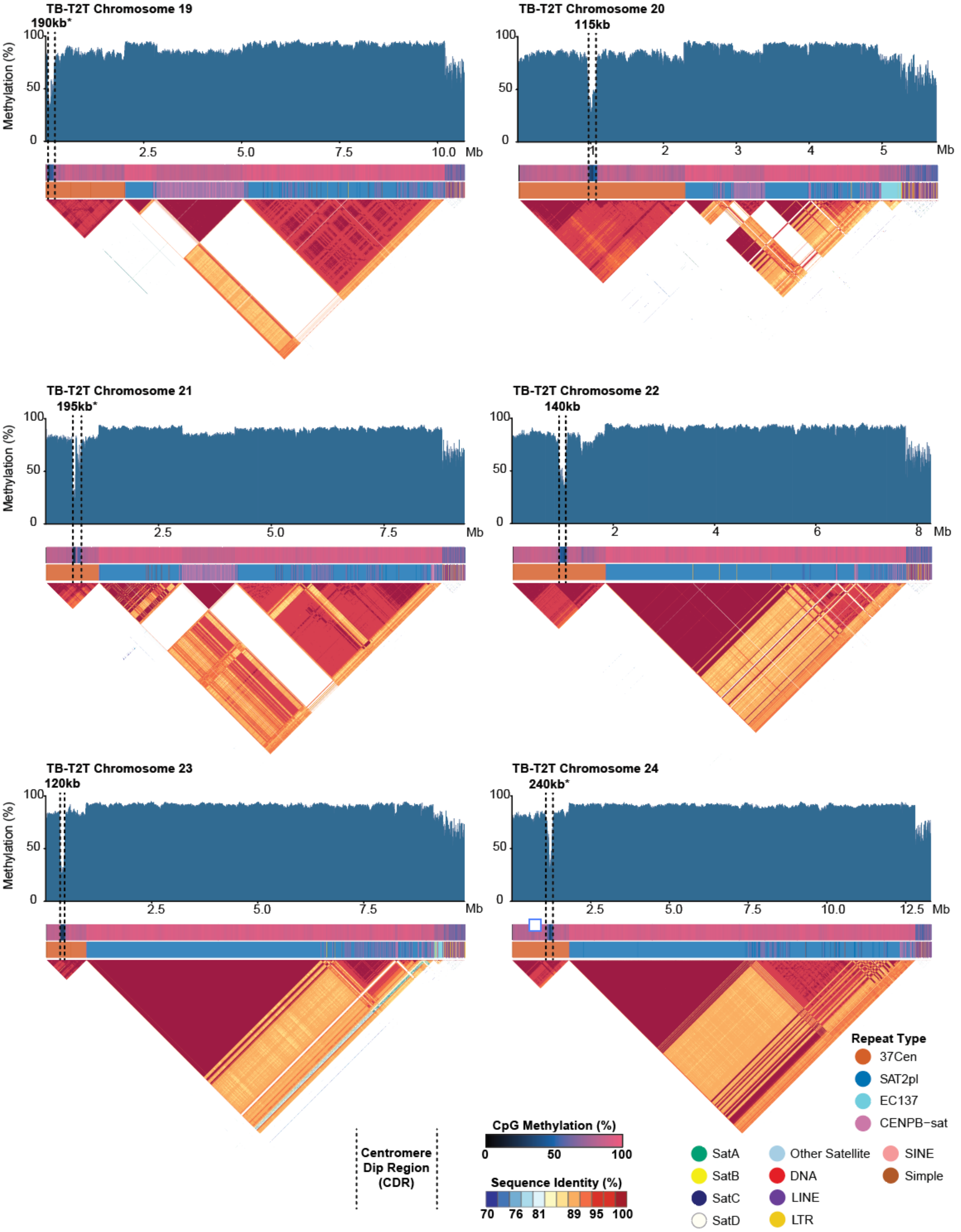

**Supplemental Figure S19: Centromere Dip Regions in TB-T2T Assembly Chromosomes 19-24.** The ONT-derived methylation profiles are shown for each chromosome as a bar plot and as a heatmap, with the centromere dip region (CDR) outlined with dashed lines and its size indicated above. Asterisks indicate regions with multiple methylation minima, whose coordinates and lengths are reported in Supplemental Table S13.

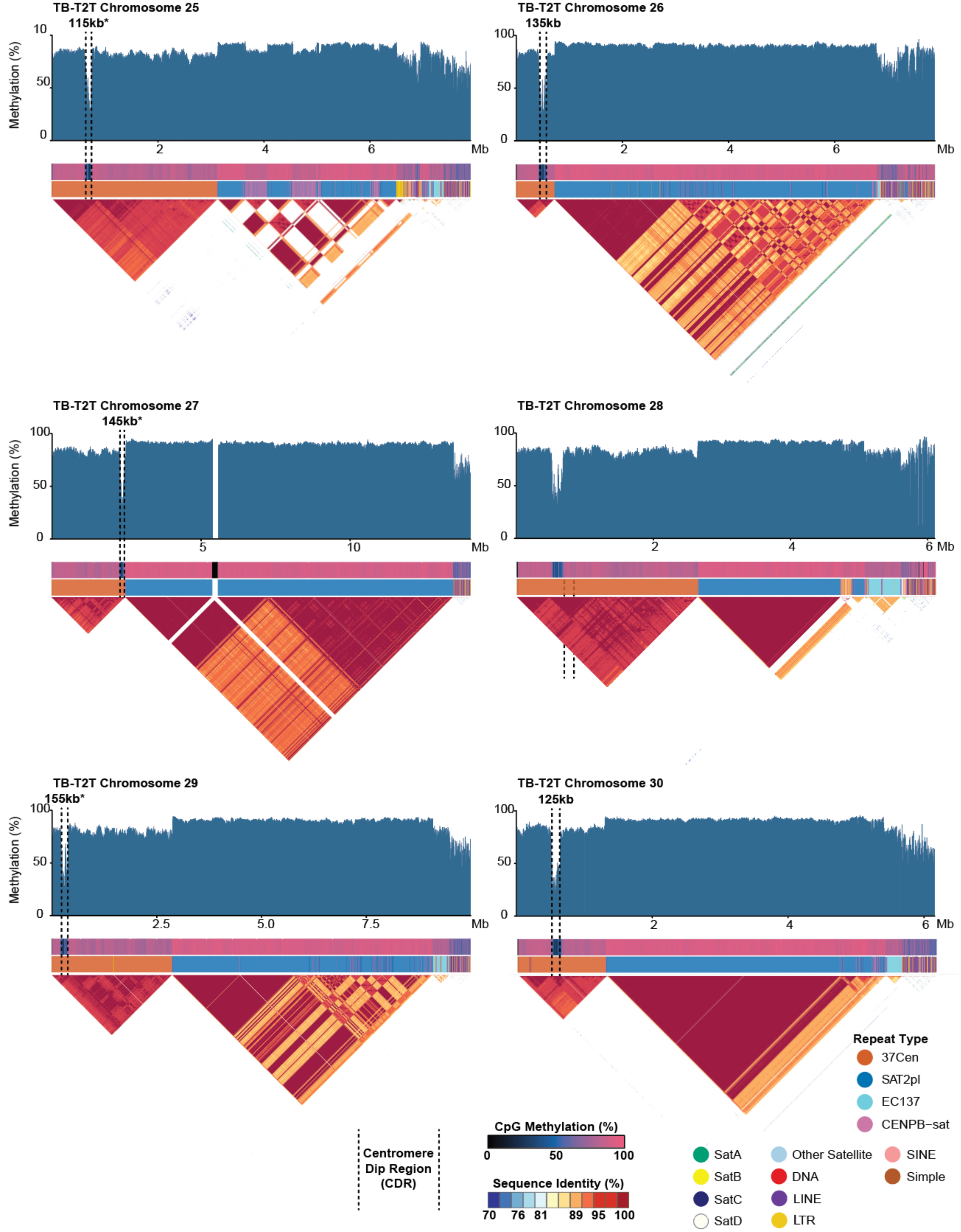


**Supplemental Figure S20: Centromere Dip Regions in TB-T2T Assembly Chromosomes 25-30.** The ONT-derived methylation profiles are shown for each chromosome as a bar plot and as a heatmap, with the

centromere dip region (CDR) outlined with dashed lines and its size indicated above. Asterisks indicate regions with multiple methylation minima, whose coordinates and lengths are reported in Supplemental Table S13.

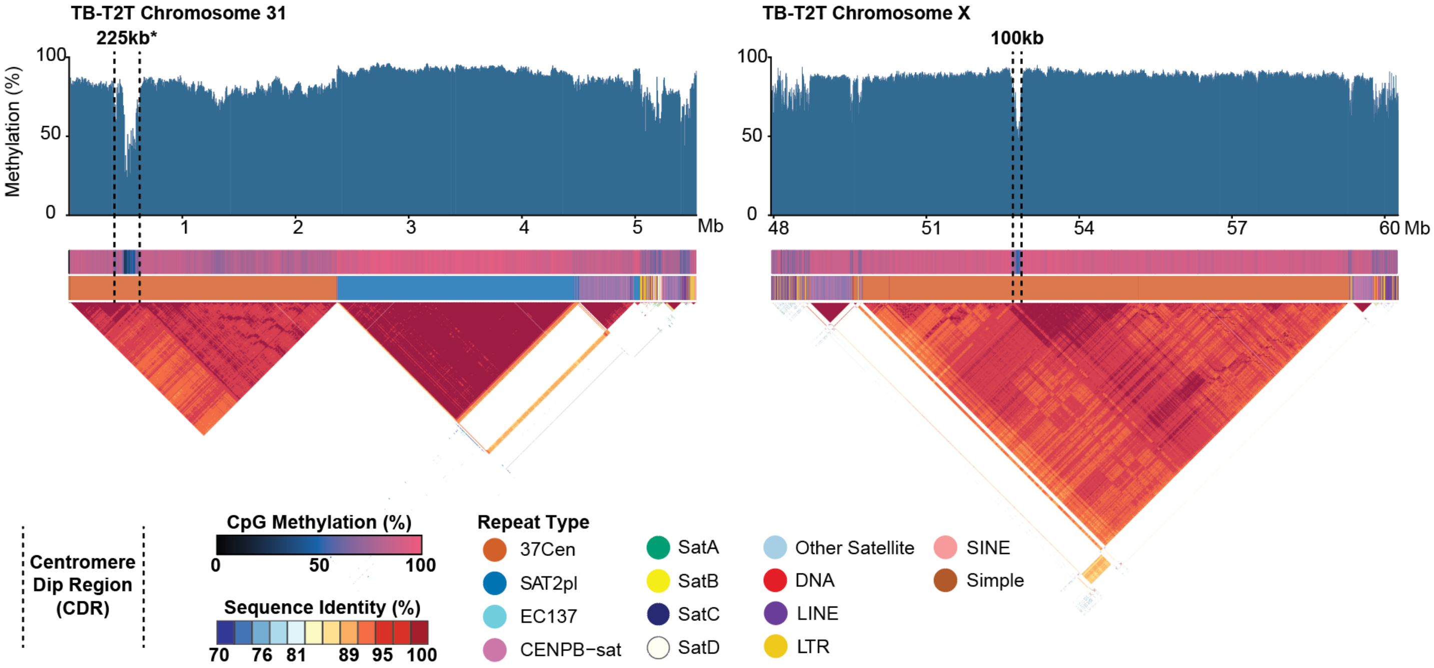



**Supplemental Figure S21: Centromere Dip Regions in TB-T2T Assembly Chromosomes 31 and X.** The ONT-derived methylation profiles are shown for each chromosome as a bar plot and as a heatmap, with the centromere dip region (CDR) outlined with dashed lines and its size indicated above. Asterisks indicate regions with multiple methylation minima, whose coordinates and lengths are reported in Supplemental Table S13.

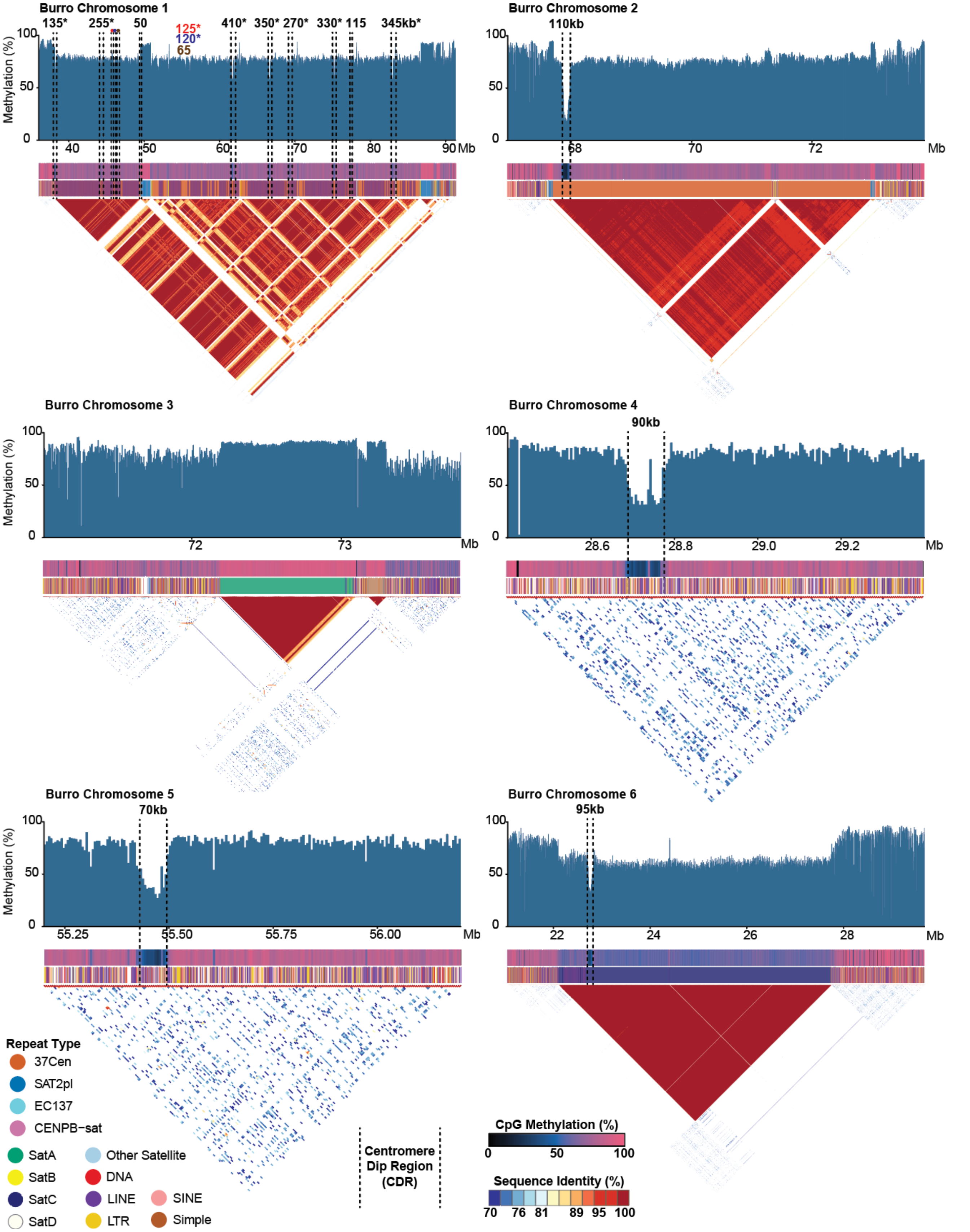


**Supplemental Figure S22: Centromere Dip Regions in EquAss-T2T Assembly Chromosomes 1-6.** The ONT-derived methylation profiles are shown for each chromosome as a bar plot and as a heatmap, with the centromere dip region (CDR) outlined with dashed lines and its size indicated above. Asterisks indicate regions with multiple methylation minima, whose coordinates and lengths are reported in Supplemental Table S14.

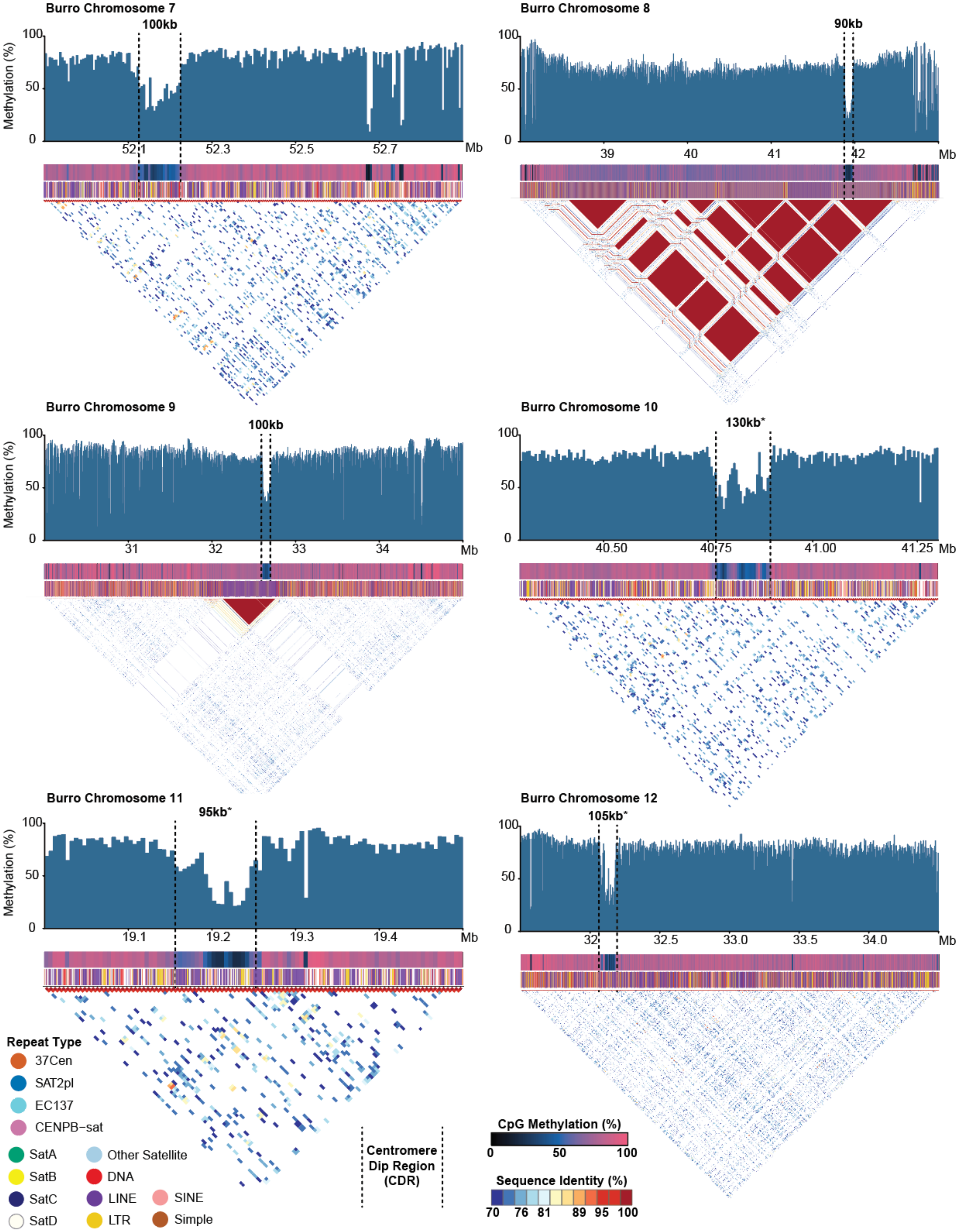



**Supplemental Figure S23: Centromere Dip Regions in EquAss-T2T Assembly Chromosomes 7-12.** The ONT-derived methylation profiles are shown for each chromosome as a bar plot and as a heatmap, with the centromere dip region (CDR) outlined with dashed lines and its size indicated above. Asterisks indicate regions with multiple methylation minima, whose coordinates and lengths are reported in Supplemental Table S14.

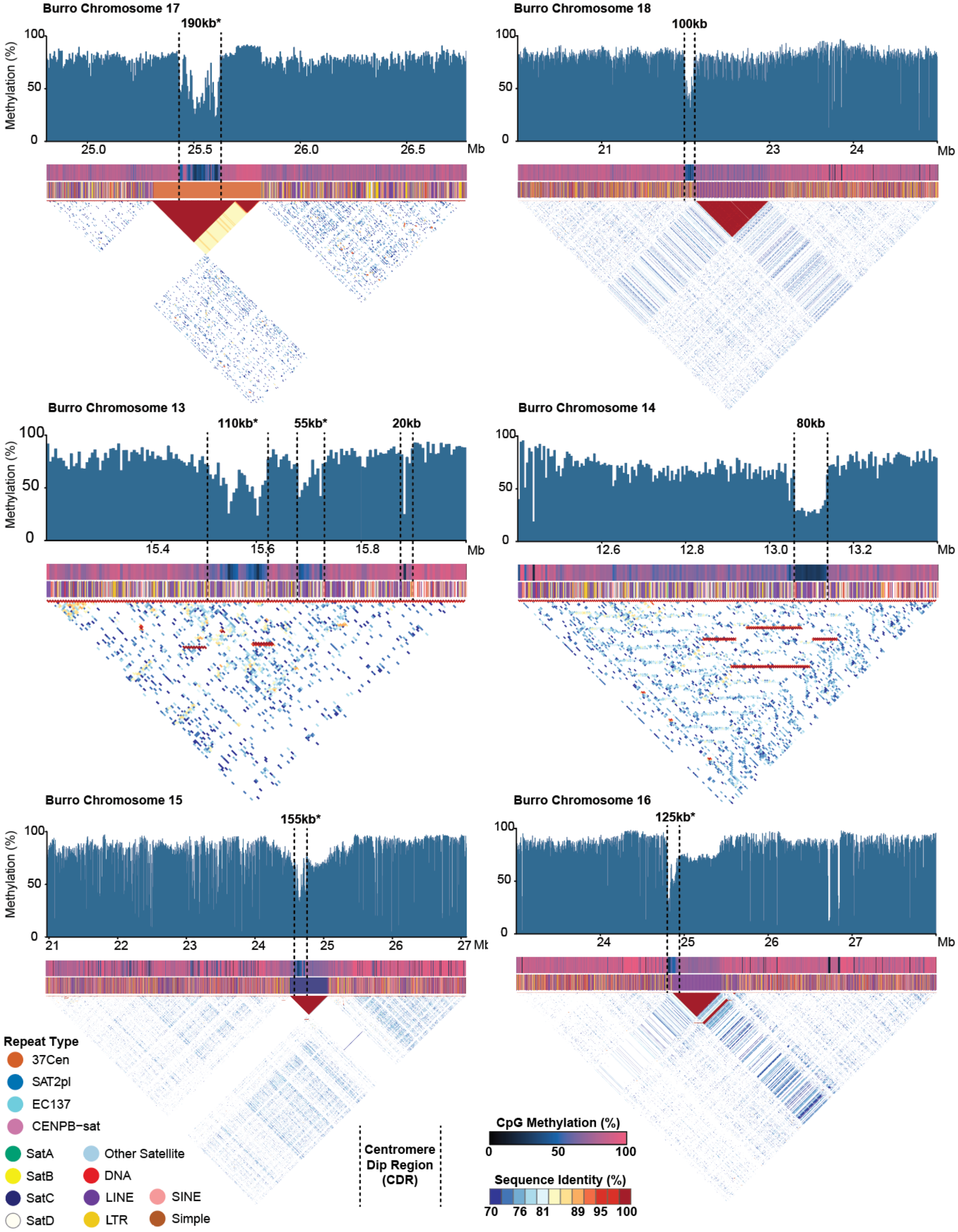



**Supplemental Figure S24: Centromere Dip Regions in EquAss-T2T Assembly Chromosomes 8-18.** The ONT-derived methylation profiles are shown for each chromosome as a bar plot and as a heatmap, with the centromere dip region (CDR) outlined with dashed lines and its size indicated above. Asterisks indicate regions with multiple methylation minima, whose coordinates and lengths are reported in Supplemental Table S14.

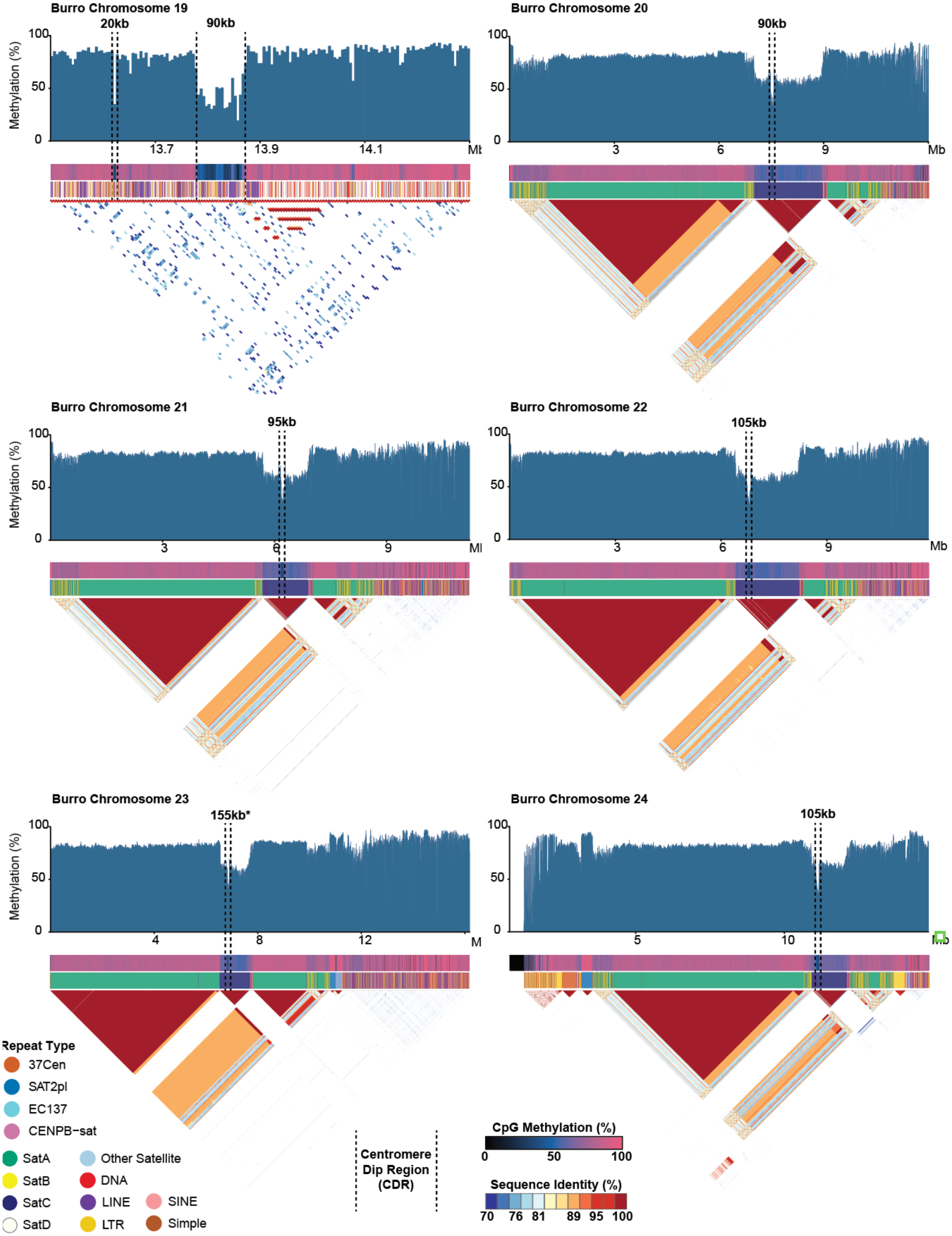


**Supplemental Figure S25: Centromere Dip Regions in EquAss-T2T Assembly Chromosomes 19-24.** The ONT-derived methylation profiles are shown for each chromosome as a bar plot and as a heatmap, with the

centromere dip region (CDR) outlined with dashed lines and its size indicated above. Asterisks indicate regions with multiple methylation minima, whose coordinates and lengths are reported in Supplemental Table S14.

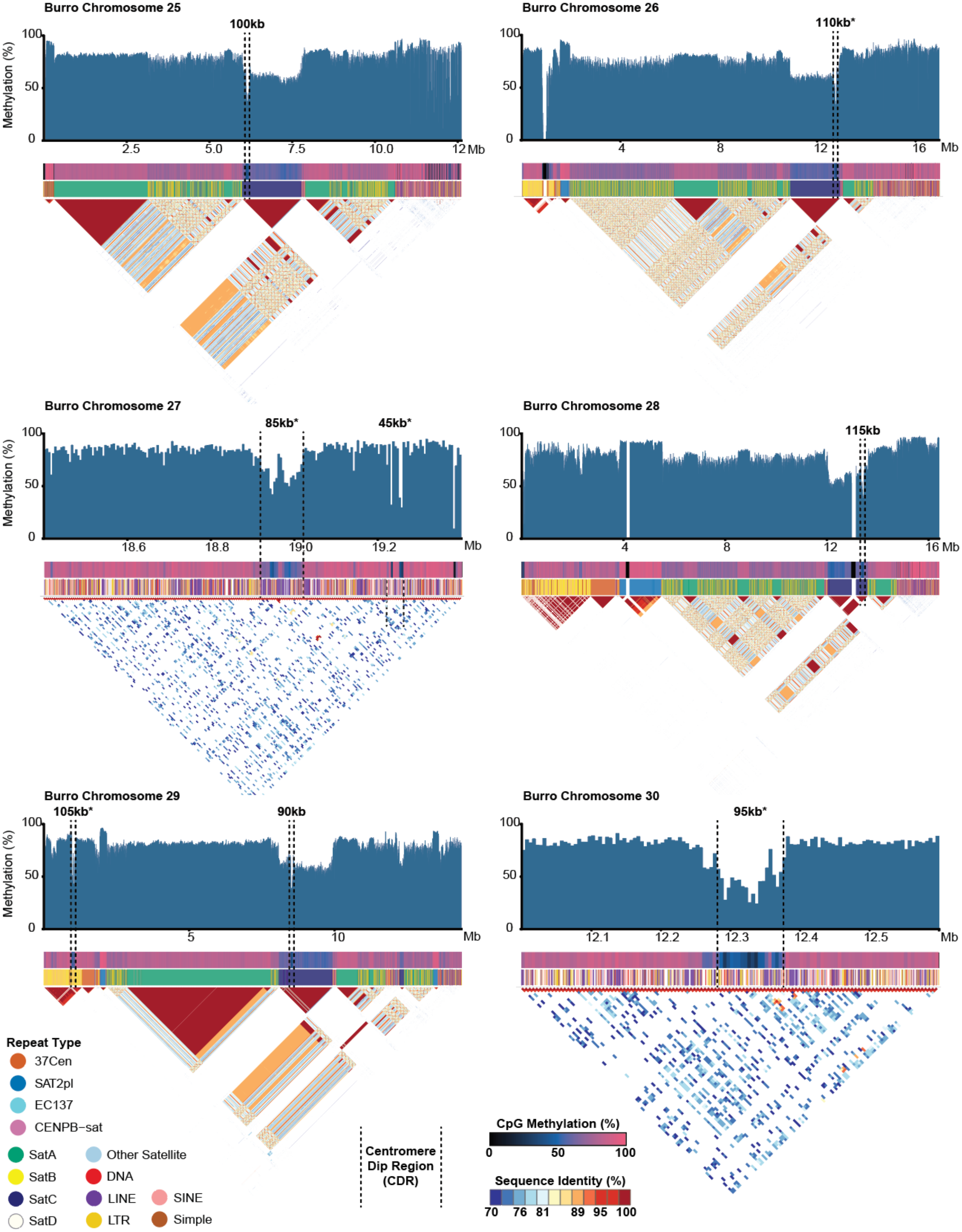

**Supplemental Figure S26: Centromere Dip Regions in EquAss-T2T Assembly Chromosomes 25-30.** The ONT-derived methylation profiles are shown for each chromosome as a bar plot and as a heatmap, with the centromere dip region (CDR) outlined with dashed lines and its size indicated above. Asterisks indicate regions with multiple methylation minima, whose coordinates and lengths are reported in Supplemental Table S14.

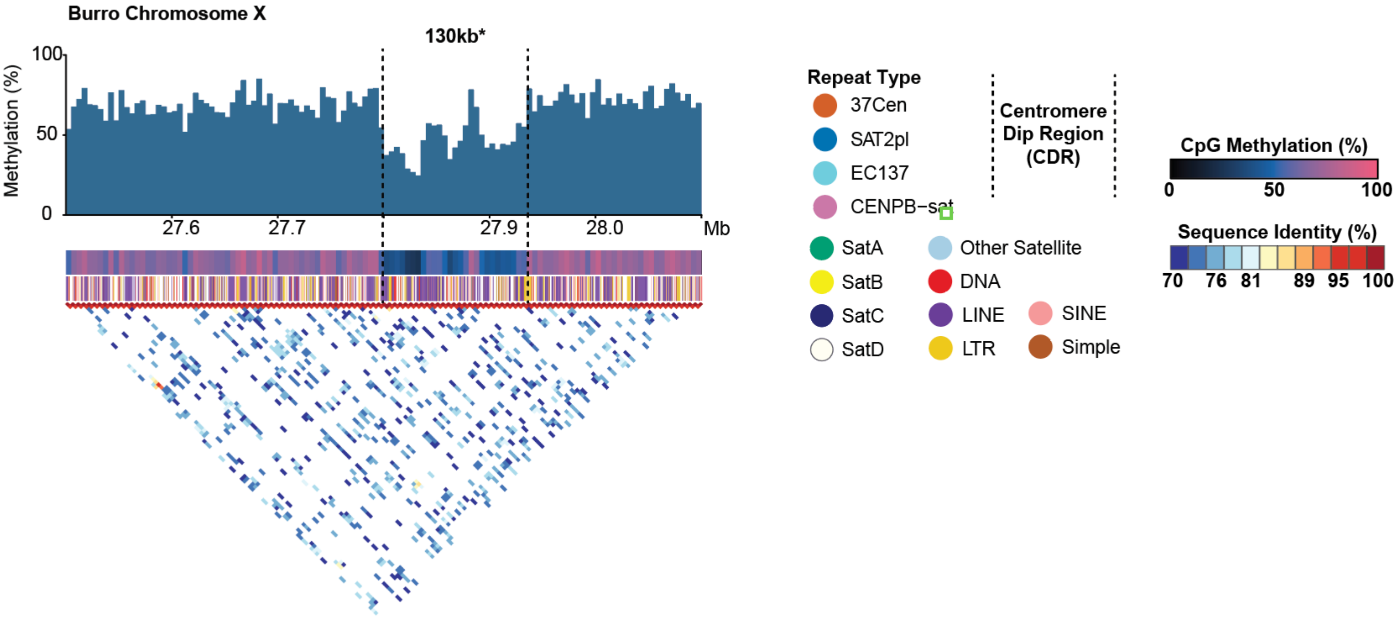


**Supplemental Figure S27: Centromere Dip Regions in EquAss-T2T Assembly Chromosome X.** The ONT-derived methylation profiles are shown for each chromosome as a bar plot and as a heatmap, with the centromere dip region (CDR) outlined with dashed lines and its size indicated above. Asterisks indicate regions with multiple methylation minima, whose coordinates and lengths are reported in Supplemental Table S14.
